# SenSeeQ reveals the heterogeneity of cellular senescence via cell-type-specific machine learning

**DOI:** 10.64898/2026.12.13.773641

**Authors:** Hagay Akiva, Valery Krizhanovsky

## Abstract

Cellular senescence contributes to aging and age-related disease, supports tissue regeneration, and suppresses tumorigenesis. However, accurate identification of senescent cells in complex tissues remains challenging due to the heterogeneity of their molecular signatures. Existing approaches often rely on predefined senescence-associated gene signatures, limiting their ability to capture context-dependent senescence states. Here, we introduce **SenSeeQ**, a machine learning-based computational framework for identifying and characterizing cell-type-specific senescence signatures in single-cell and single-nucleus RNA sequencing datasets. SenSeeQ integrates biologically informed senescence scoring with support vector machine-based feature selection and classification to derive predictive molecular signatures within individual cell populations. Applying SenSeeQ to human lung and brain transcriptomic datasets reveal substantial heterogeneity of senescence-associated transcriptional signatures, with limited overlap in predictive features across cell types. Our analyses identify cell types that contribute to the senescence-associated cellular burden in lung diseases and in Alzheimer’s disease in humans and in mouse models. Together, our findings reveal the cell-type-dependent nature of senotypes and demonstrate the potential of SenSeeQ to dissect the molecular heterogeneity of cellular senescence across tissues and disease contexts.

## Introduction

Cellular senescence (CS), a stable cell cycle arrest of cells in response to stress, accompanied by a persistent DNA damage response and a profound secretory phenotype, is one of the hallmarks of aging [1–4]. Accumulation of senescent cells (SnCs) in tissues with age is detrimental to organ function and homeostasis due to augmented inflammatory secretion of pro-inflammatory molecules, known as senescence-associated secretory phenotype (SASP) [5, 6]. Thus, SnCs accumulation limits healthspan and lifespan. CS is triggered in response to stressors like telomere shortening, genotoxic, oncogenic, and oxidative stressors. It is manifested by durable cell cycle arrest, persistent DNA damage response, SASP, mitochondrial dysfunction, altered metabolism characterized by lysosomal dysfunction, heterochromatin formation, and abnormal lipids accumulation [1, 2, 4, 6–14]. These pathways contribute to the heterogeneity of cellular senescence. Each of these pathways can be activated in different contexts, though when converged in cellular senescence, permanent cell cycle arrest is the most prominent and distinctive feature of cellular senescence [2, 9, 15, 16]. CDKN1A and CDKN2A cyclin dependent kinases inhibitors are key regulators of cell cycle arrest, which are activated in response to senescence triggers. SnCs comprise small percentage of cell populations, have different degree of activation of senescence pathways but all of them dwell in permanent cell cycle arrest, activation of survival pathways and SASP [1, 2, 9, 17–20]. These properties contribute to their deleterious effect on tissue physiology.

Chronic age-related lung diseases are characterized by accumulation of SnCs [21–26]. As some of the etiologies of these diseases are still regarded as idiopathic-age-related, the deteriorating effects of SnCs accumulation in these contexts are becoming more evident. Experiments with mouse models strengthen the inferential causality between elevation of senescence in cells of lungs that underwent fibrosing assault, silencing of Cdkn1a to reduce SnCs burden in the lung tissues, and alleviating pulmonary fibrosis [27, 28]. Human patients suffering from pulmonary arterial hypertension, a clinical sign of pulmonary fibrosis, present higher CS levels [29]. However, the cellular identity of SnCs that accumulate in lung disease and the relative contribution of different cell types to the SnC accumulation are less well understood.

The identification of this relative contribution was limited due to technical approaches for identification of SnCs. Historically, the SA-β-gal assay was the ultimate detection method for SnCs. The inherent limitation of the SA-β-gal assay is being performed *ex-vivo*, reducing the reliability of the deduced information to reflect *in-vivo* environments. Generalized transcriptional detection methods combining numerous markers of CS in various cell types are required to decode SnCs signatures, senescence associated pathways and dynamics [30, 31]. Hence, alongside the development of RNA sequencing technologies, computational programs built to assign senescence scores to cells were developed. SenMayo gene set [32] is composed of 125 senescence associated genes, product of a computational program built to identify enriched senescence related features. By applying SenMayo gene set module score the researchers created a scale that was coherently reduced or elevated depending on the age of tissue studied. More recently, Altulea et al. developed SenFlag [33], a conserved senescence-associated gene signature derived from the systematic integration of bulk and scRNA-seq datasets encompassing multiple experimentally induced senescence models. SenFlag identifies SnCs through four principal transcriptional features of CS: reduced expression of proliferation-associated genes, downregulation of chromatin-associated HMG proteins, increased expression of cell-cycle regulators, and enhanced lysosomal activity. Similarly, SenePy [34] and SenCID [35], are Python tools built to scale cells based on predesigned gene sets dependent on cell type and senescence identities, respectively. Both programs were built for scRNA-seq data, and their relative contribution is together acknowledging cell type specific senescence signatures, as well as deliberating different senescence identities in the same cell type. Single-cell transcriptomic technologies have substantially advanced our understanding of tissue physiology aging, and disease associated cellular alterations. However, the accurate identification of SnCs in sc/snRNA-seq datasets remains challenging due to the inherent heterogeneity of senescence-associated transcriptional profiles across cell types, tissue microenvironments, and senescence inducing stimuli. This biological heterogeneity, compounded by technical variability across sequencing platforms, may limit the sensitivity and generalizability of predefined senescence signatures. Thus, there remains a need for adaptable computational approaches capable of capturing context-dependent senescence signatures while accommodating the biological and technical diversity of single-cell transcriptomic datasets.

To characterize the heterogeneity of SnCs signatures across human cell types, we analyzed scRNA-seq data from the Human Lung Cell Atlas (HLCA) [36] and single nucleus RNA sequences (snRNA-seq) of the human brain [37–40]. We identified cell-type specific senescence signatures and used them to quantify SnCs burden across a range of human lung and brain pathologies. In the lung, alveolar macrophages (AM) emerged as a prominent cellular source of SnCs across multiple pathological conditions. As a proof of principle, we further examined SnCs prevalence in a murine model of lung fibrosis and observed broader accumulation of SnCs in diseased lungs. In the human brain, SnCs prevalence increased with advanced ages and in pathological conditions, with senescent Microglia showing a particularly pronounced enrichment in Alzheimer’s disease (AD). To identify the transcriptomic features that most strongly contribute to SnCs classification, we employed support vector machines (SVMs) algorithms. We subsequently used these features to refine SnCs quantification and characterized associated senescence-related pathways (SRPs). Collectively, our findings indicate that accurate transcriptome-based identification of SnCs requires cell type specific rather than universal senescence signatures. Based on these findings, we developed SenSeeQ, an analytical framework for deriving cell type-specific SnCs signatures directly from sc/snRNA-seq dataset. SenSeeQ provides a systematic approach for identifying and quantifying SnCs in human and mouse datasets and may facilitate a more precise characterization of their contribution to aging and disease.

## Results

### Weighted scoring algorithm identifies senescence signatures in PF and ILD

Gene expression signatures are used to identify specific cell populations in scRNA-seq datasets. The classical models of cellular senescence (CS) were established in tissue culture and therefore, most of the signatures describing SnCs are derived from the data based on SnCs in culture. To find the common features between publicly available databases we analyzed the SnCs signatures from KEGG, Reactome, SenMayo and Gene Ontology (GO) databases (Supp. Fig. 1). Surprisingly, we have found no shared genes between these signatures. Therefore, we decided to develop a methodology that will allow us to identify specific SnCs signatures in human datasets.

Age-related lung diseases, especially pulmonary fibrosis (PF) and interstitial lung disease (ILD), are characterized by marked accumulation of SnCs that play a role in the development of this pathology [21–26, 29, 41, 42]. Therefore, we focused on scRNA-seq datasets derived from lung tissue of PF and ILD patients and from normal lungs. We downloaded and integrated scRNA-seq datasets of PF, ILD and normal cells deposited in the integrated Human Lung Cell Atlas [36] (HLCA, see distribution of cells’ origin studies in supp. table 1). We first set to identify the variety of cell types present in these datasets. After integration and UMAP dimensional reduction of the transcriptomes of all cell types in the integrated dataset (Fig. 1 A), we identified 20 distinct cell types based on the modified cell type annotation, including both lung resident and immune cells. The cell type distribution (Fig. 1A) showed that the cells clustered by their types, indicating a valid integration and quality control. The data was generated from 258,463 cells from 93 donors, including 73,425 cells from 31 normal patients, 145,680 cells from 52 PF patients, and 39,358 cells from 10 ILD patients. Analysis of cell type composition in the integrated dataset demonstrated that the cell type abundance (Supp. Fig. 2, 4, and Table 1) is comparable to the relative abundance of these cell types in the lung tissue.

**Figure 1.**
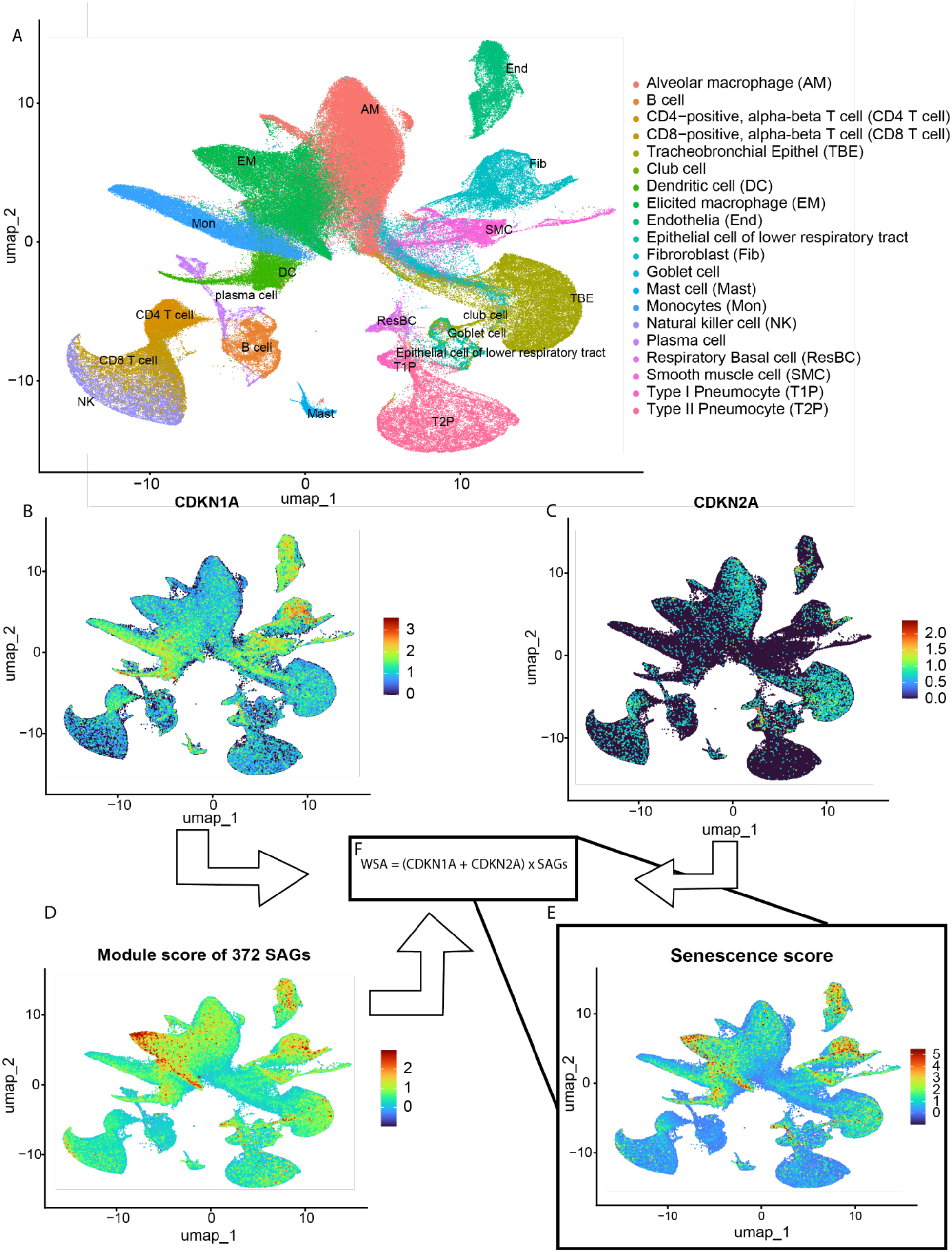
The flow of WSA applied on human lung pathologies. Weighted senescence detecting algorithm (WSA) applied on the integrated Seurat object containing datasets from human lung cell atlas of normal, interstitial lung disease (ILD) and pulmonary fibrosis (PF) patients. **A.** UMAP plot presenting the cellular composition in the integrated object. **B, C** and **D.** Feature plots depicting expression patterns and scores of CDKN1A, CDKN2A, and the senescence-associated genes (SAGs), respectively. **E.** Feature plot of the weighted senescence score calculated using WSA. **F.** Arithmetic representation of the WSA.

To explore cell type specific senescence signatures, we initially developed a weighted scoring algorithm (WSA) based on combination of published senescence gene sets and the expression of central cell cycle arrest regulators of senescence CDKN2A (p16) and CDKN1A (p21) (Fig. 1 B-E). The combination of published senescence gene sets was composed of module score of 804 senescence associated genes (SAGs) derived from KEGG (hsa04218), Reactome (R-HSA-2559583) and SenMayo gene sets [32] (Fig. 1B). The analysis of SAGs score shows widespread expression pattern, based on 372 genes identified in this data, demonstrating that this score alone is not suitable to distinguish SnCs in reliable manner (Fig. 1 D).

To identify SnCs with better precision we therefore combined the SAGs score with the sum of CDKN1A and CDKN2A genes expression scores to create the WSA scoring (Fig. 1B-E). The arithmetic representation of the WSA scoring method is as follows: [(CDKN1A+CDKN2A) x SAGs]. The feature plot of the WSA scores (Fig. 1E) displayed better contrast between high and low scored cells, with higher scores distributed amongst more cell types compared to SAGs scores alone. The WSA scores fluctuate between −3.25 and 64.74. The variance of the WSA scores is significantly higher than the variance of the SAGs scores (0.272 vs 0.085, respectively, p < 0.0005), supporting bigger differences between cells.

We hypothesized that the transcriptomes of the cells with the highest WSA scores are more likely to represent SnCs profiles. Accordingly, we categorized cells as “High” (score > 99% of WSA scores) and performed pathway analysis of these cells. First, to test the hypothesis, we performed differential expression analysis of all cell types (grouped together, Global Senescence Scale) categorized as “High” SnCs Vs. “non-SnCs” (WSA scores <= 0). We found many Differentially Expressed Genes (DEGs, depicted in Supp. Fig. 3). However, over representation pathway analysis (ORA) did not produce any upregulated senescence-related pathways (SRPs) using default threshold parameters for selection of upregulated DEGs (p value adjusted < 0.05 and average Log2FC > 0.25). By raising the thresholds of selection to the highest one percentile of log2FC and lowest one percentile of p value adjusted we received total of 101 DEGs and identified one SRP - *“senescence and autophagy in cancer”* from WikiPathways, implying that this DEGs list can indicate senescence in various cell types with high sensitivity, albeit low specificity. The challenges in identifying SRPs may reflect the extent to which inherent transcriptional differences between cell types dominate pathway enrichment analysis, potentially masking senescence-associated molecular alterations. This raises the possibility that cell type-specific senescence signatures may better capture the transcriptional changes underlying cellular senescence and reveal SRPs that otherwise remain obscured by inter-cell-type heterogeneity.

### Identification of cell type-specific senescence burden using SnCs ratios and WSA scores

We next aimed to evaluate the senescence burden in normal and diseased lung samples. We hypothesized that this burden should be assessed by comparing SnCs ratios both within each cell type and across lung disease statuses. To compare SnCs abundance, we used a chi-square test to assess differences in “High” SnCs ratios per cell type and between normal vs. ILD and normal vs. PF lungs (Fig. 2 A, B, respectively). Using the Global Senescence Scale, we estimated SnCs ratios in normal, ILD and PF lungs. We found significantly (p < 0.0005) higher SnCs ratios in fibroblasts (Fib), tracheobronchial epithelia (TBE), smooth muscle cells (SMC), endothelial cells (End), alveolar macrophages (AM), elicited macrophages (EM), monocytes (Mon), and dendritic cells (DC) in ILD lungs compared with normal lungs (Fig. 2 A). Similarly, we found significantly (p < 0.0005) higher SnCs ratios in type 2 pneumocytes (T2P), Fib, End, AM, EM, Mon, and DC in PF lungs compared to normal lungs (Fig. 2 B). Furthermore, while comparison of zero SnCs ratios can be statistically impossible when one group has a denominator that equals zero, or less accurate when the integrated cells are from different origins, we find that various normal cell types had zero SnCs ratios while ILD or PF measured higher values. The SnCs ratios of respiratory basal cells (ResBC), goblet, mast, plasma, CD4 and CD8 positive, alpha-beta T cell (CD4/CD8 T cell) and natural killer (NK) cells were all measured zeros in normal lungs while their cells count was higher than zero (Fig. 2 C) and their counterparts SnCs ratios were positive in ILD or PF samples (Fig. 2 A, B). These data indicate an increase in senescent populations in multiple cell types in diseased lungs.

**Figure 2.**
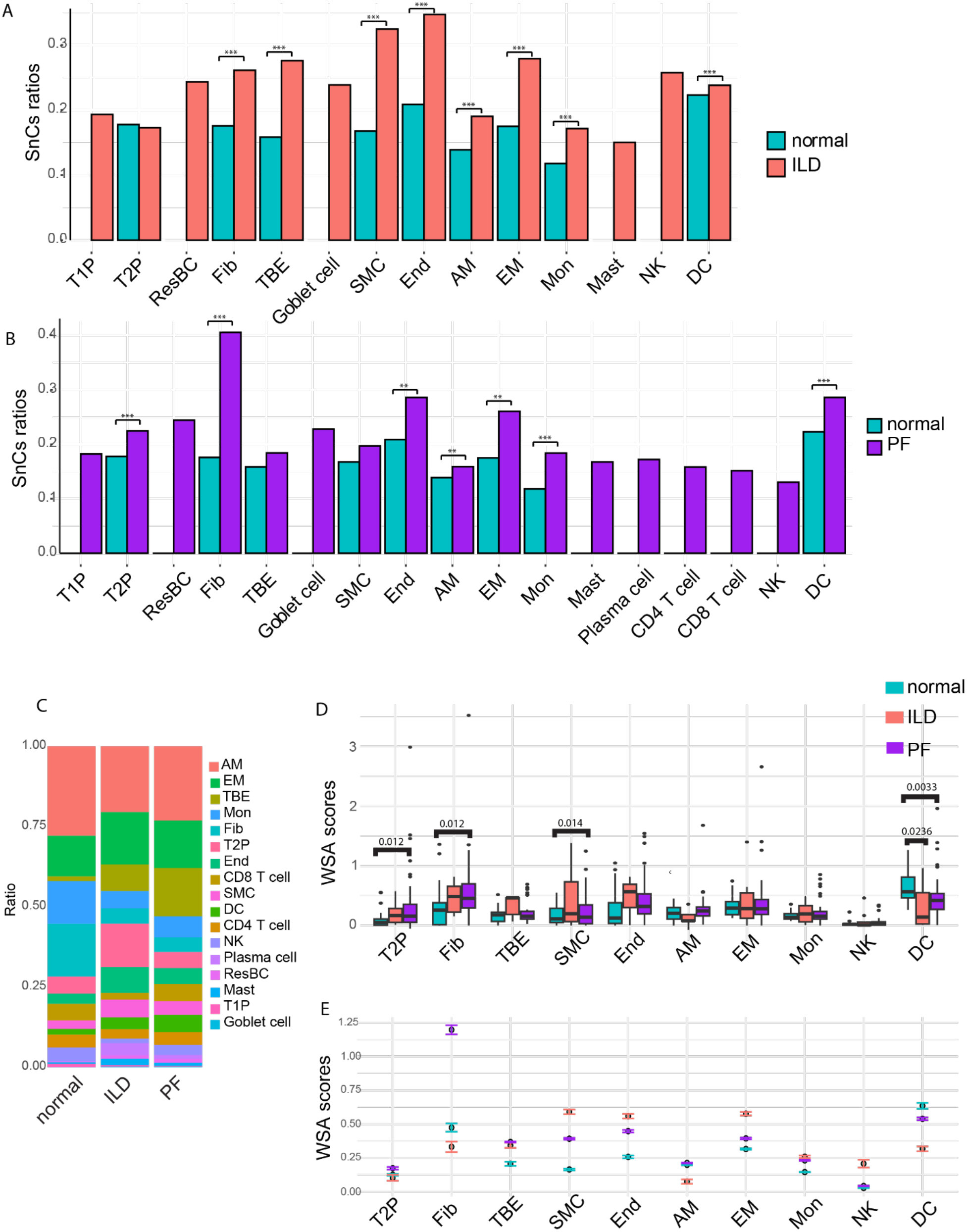
The comparative analyses of cell type specific CS levels identify cell types with increased senescence burden. WSA was used to rank and scale all cells uniformly. Cells ranked amongst the highest one percentile of WSA scores were considered as “High” SnCs. **A**, **B.** Comparisons of “High” SnCs ratios between normal vs. ILD, and normal vs. PF, respectively. P values were computed using Chi-squared test. **C.** Cell type ratios in normal, ILD and PF lungs. **D.** Box plot describing the statistical analyses of WSA scores distribution normalized by donor at each cell type. P values adjusted were computed using pairwise Wilcoxon test with Bonferroni correction. **E.** Comparative display of the means and standard errors of the WSA scores between lung conditions across cell types.

To evaluate the contribution of each cell type to senescence, we adjust the senescence burden by the proportional representation of each cell type. We, therefore, examined the cellular composition of normal, ILD and PF lungs (Fig. 2 C) and combined it with cell type specific SnCs ratios. Interestingly, AMs constitute the most prevalent cell type in normal, ILD and PF lungs (27.8%, 20.5%, and 23.1%, respectively). The SnCs ratios of AM are significantly higher in both ILD and PF than normal lungs (0.005, 0.0018 and 0.0007, respectively, p value < 0.005, Fig. 2 A, B), suggesting that AM contribute significantly to overall senescence burden. Similarly, EM are the second most prevalent cell type in normal, ILD and PF lungs (12.5%, 16.3%, and 14.7%, respectively). The SnCs ratios of EM are significantly higher in PF and ILD than normal samples (0.021, 0.027 and 0.003, respectively, p value < 0.005), suggesting that EMs contribute to the senescence burden as well. Another myeloid cell type, Mon, are amongst the top 5 most prevalent cell types in normal, ILD and PF lungs (13.3%, 5.3% and 6.5%, respectively) and their SnCs ratios are significantly higher in PF and ILD than normal samples (0.003, 0.004 and 0.0002, respectively, p < 0.005). Altogether AM, EM and Mon account for most cells across datasets, and their SnCs ratios are approximately 10-fold higher in ILD and PF lungs than normal lungs. Therefore, these immune cells constitute the majority of SnCs in the lung and their presence is significantly increased during lung diseases PF and ILD.

The non-immune resident cell types also contribute to senescence burden in the diseased lung. Specifically, the prevalence of TBE is increased in PF and ILD compared to normal lungs (15, 8.3 and 1.5, respectively, Fig. 2 C), yet senescent TBE cells ratios are only significantly higher in ILD than in normal lungs (0.026 and 0.0018, respectively, p < 0.0005, Fig. 2 A). The prevalence of another epithelial cell type, T2P cells, is higher in ILD than PF and normal lungs (13.5, 5 and 5.4, respectively), yet senescent T2P cells ratio is significantly higher in PF than normal samples (0.011 and 0.003, respectively, p < 0.0005 Fig. 2 B). Therefore, TBE cells, but not T2P cells, might contribute to senescence levels in ILD lungs due to their increased prevalence. Both TBE and T2P cells can contribute to senescence burden in PF lungs due to higher amount of total TBE cells and high senescence ratio in T2P cells in this disease.

Specific cell populations contribute to increased senescence burden in the diseased lungs. To evaluate this contribution by an independent approach we evaluated senescence scores in different cell types in all three conditions. We hypothesized that detection of SnCs using cell type specific scale of WSA scores should have higher specificity than using WSA scores created from different cell types. Accordingly, we computed WSA scores within each cell type individually to create a separate scale for each cell type. We compared the WSA scores across normal lungs, ILD and PF of each cell type normalized to donors and disease (Fig. 2 D). This analysis demonstrated the distribution of WSA scores across the three conditions per cell type and identified that T2P, Fib, SMC and DC as cell types with significant differences in WSA scores between conditions. To clearly demonstrate the differences between the averages of the WSA scores we plotted the averages and SE of each cell type in each condition (Fig. 2 E). Overall, most cell types, except DC, had higher scores in, either or both, PF and ILD compared to normal samples. Specifically, we identified a significant increase in WSA scores in PF compared to normal samples in T2P (p = 0.012, averages 0.17 and 0.12, respectively), Fib (p = 0.011, averages 1.2 and 0.47, respectively) and End cells (p = 0.014, averages 0.44 and 0.26, respectively). The distribution of WSA scores of DC significantly decreased (p < 0.05) in diseased lungs compared to normal lungs. The two independent types of analysis demonstrated a significant increase in senescence burden identified by both SnCs ratio and WSA scores in T2P cells in PF, suggesting a substantial contribution of senescent T2P cells to this disease.

### Analyses of cell type-specific senescence signatures reveals vast heterogeneity

Following our initial analyses indicating a cell type-specific contribution to senescence burden, we sought to substantiate these findings with additional evidence of CS per cell type, and to quantify the heterogeneity between cell types. We hypothesized that SnCs profiles should be associated with SRPs in order to substantiate their senescence state. Therefore, we performed cell type specific differential expression of genes between “senescent” and “non-senescent” cells followed by pathways analysis to identify SRPs. We were able to identify total of 10 different SRPs from KEGG, Reactome, and GO databases in 6 cell types: AM, DC, Fib, TBE, NK cells, and EM. We found 6 SRPs in AM, 4 in DC and Fib, 3 in TBE and NK cells, two in EM and one in T2P (Fig. 3 A). Therefore, the cells we previously designated as senescent produced these senescence-related SRPs, thus confirming that they are senescent. However, we could not know whether the other cell types that did not produce any SRPs are less likely to be senescent because of statistical limitations (e.g. low number of cells) or if their transcriptome is less likely to fit the known senescence features found in our WSA. To partially address this question, hierarchical clustering was employed to examine the correlations between WSA scores and cell-level enrichment scores for curated SRPs, calculated using Gene Set variation analysis (GSVA). The analysis encompassed pathways selected from KEGG, Reactome, and GO:BP, alongside a “*unified senescence score*” derived from the averages scores of pro-senescence pathways, deducted by the GO:BP pathway *“negative regulation of cellular senescence”* (Fig. 3 B). Evidently, there is large heterogeneity between types of SnCs in terms of their transcriptional senescence profile, denoted as varied scales of colors between cell types (columns) in the same pathway (row). Intriguingly, the “*unified senescence score*” pathway is found closest to the “*negative regulation of cellular senescence*” (Fig. 3 B), which never was found upregulated in neither of the senescent cell types. Subsequent correlation analysis between WSA scores and the “*unified senescence score*” pathway (Fig. 3 C) found that the correlation estimates of Fib, TBE, AM and DC were significant and positive, suggesting that their transcriptional senescence profile is more likely to fit the corresponding SRPs found in the curated databases. However, in the rest of the cell types, the analysis mostly shows insignificant and inconsistent correlation estimates between our WSA scores and the “*unified senescence score*”. These findings reveal substantial cell type-specific heterogeneity in senescence-associated transcriptional profiles and highlight the limited ability of existing curated gene signatures to consistently capture this diversity.

**Figure 3.**
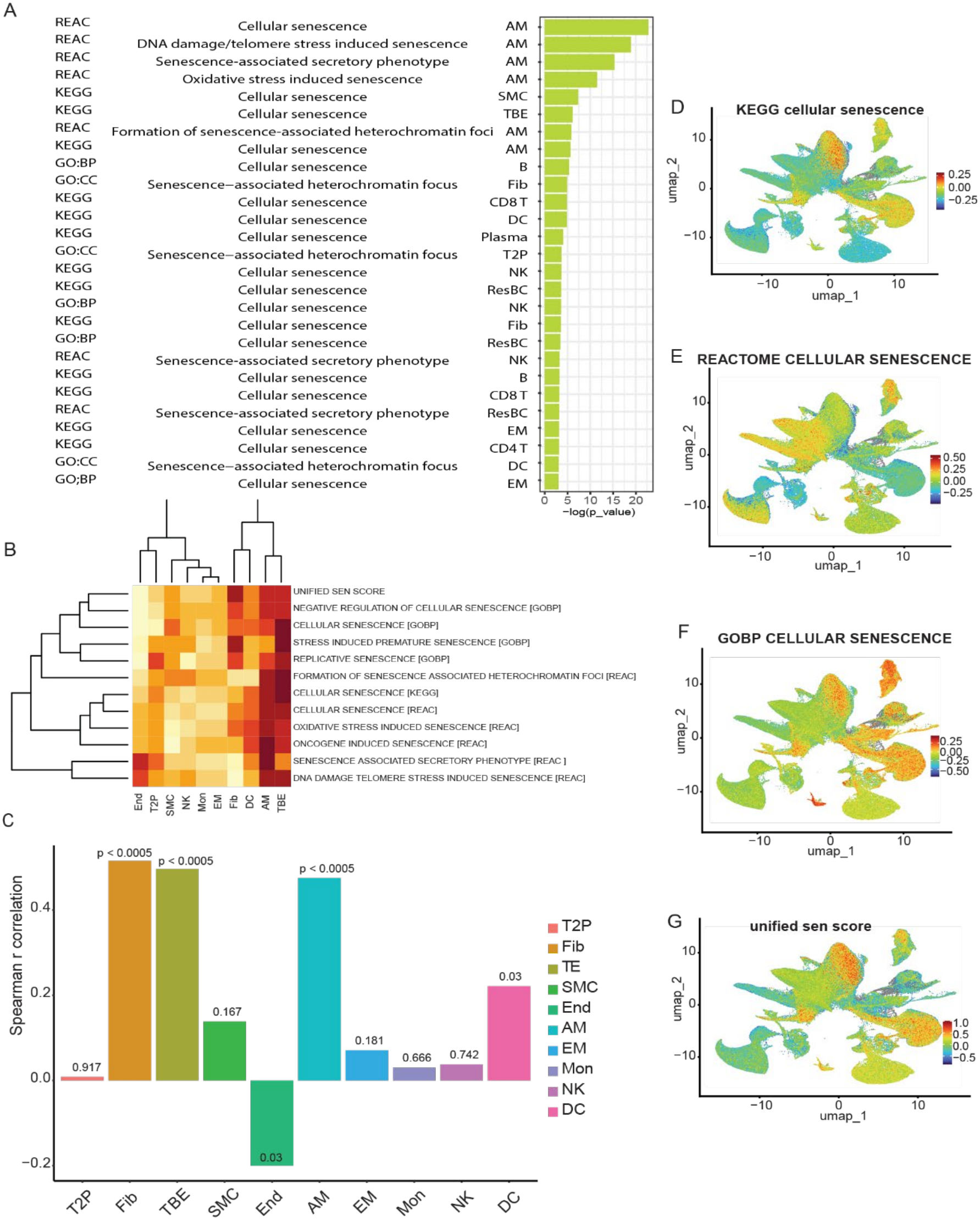
Comparative analyses of senescence related pathways (SRP) across SnCs from different cell types. Exploratory pathways analysis of WSA “High” SnCs was performed. **A.** Horizontal bar plot presenting the −log p value of the SRPs found in each cell type. **B.** Heatmap showing the Spearman rho estimate correlation scores between our WSA scores and selected SRPs from GO, KEGG and Reactome in “High” SnCs types: AM, DC, Fib, TBE, NK, EM, T2P, End, SMC, and Mon. The color scale (red - high, yellow – low) signifies the score of each cell type population. **C.** Spearman correlation between our WSA scores and a unified senescence score, resultant of 11 SRPs found in GO, KEGG and Reactome, applied by GSVA in each cell type. The bars are the ‘rho’ estimate R, and the p values are indicatedas numbers on the bars. **D, E, F, G.** Feature plots of CS pathways from KEGG, Reactome, GO, and unified senescence score of the 11 previously mentioned pathways.

We aimed to clarify the sources of heterogeneity between SRPs. Previous analyses shown that definitions of CS are very heterogeneous depending on their annotated source. Thus, we aimed to evaluate if definitions of CS by different databases are present in the same cells’ populations. GSVA was used to score cells based on CS features from KEGG (Fig. 3 D), Reactome (Fig. 3 E), and GO (Fig. 3 F) databases, and a unified score composed of all 11 SRPs described above (Fig. 3 G). Apparently, different parts of the UMAPs are highlighted in these plots, implying inconsistent genes sets of CS in these databases. This analysis indicates at least partial lack of co-expression of senescence signatures in different cell types. These analyses underscore the differences in the definitions of CS in KEGG, Reactome and GO and suggest the need for signatures corrected for a cell type.

### Recursive Feature Elimination of Support Vector Machine learning algorithms extracts cell type-specific senescence signatures

While the senescence signatures are heterogeneous, we set to identify if they still have shared DEGs between different cell types. For this analysis, we selected only significant (p adjusted < 0.05) DEGs that were repeatedly found in at least 4 different cell types, raising the criteria for inclusion, and subsequently extracting core of 30 senescence related DEGs (Fig. 4 A). We, indeed, observed low LogFC values for most of the 30 DEGs included in the senescence related DEGs list, and low similarities between most of the cell types in terms of senescence gene signatures. This result further supports the concept that senescence signatures are cell type specific.

**Figure 4.**
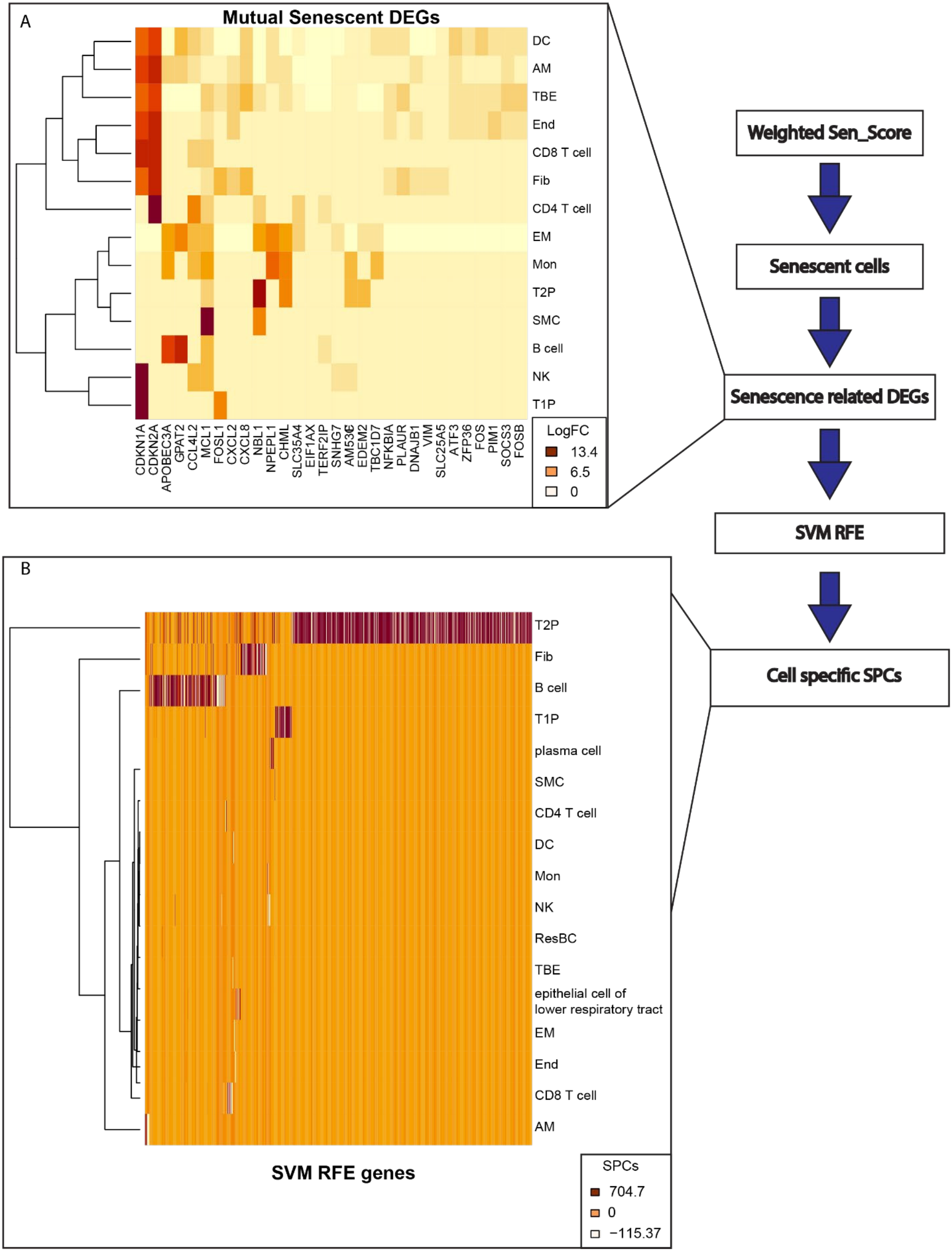
WSA vs. SVM-RFE identifies cell type specific senescence related signatures. The transition from WSA to SVM learning algorithms was designed to extract senescence - related DEGs and senescence predicting coefficients (SPCs), respectively. **A.** Heatmap showing the 30 most common DEGs produced by differential expression between “High” and “Low” senescence cells produced by the WSA. All DEGs’ p value adjusted < 0.05. The color scale represents the Log 2-Fold Change. Only DEGs that were mutual to at least 4 cell types were extracted. **B.** Heatmap showing the SPCs values produced in the SVM-RFE process. The color scale signifies the SPC value across cell types.

This led us to ask if it is possible to compute a score for senescence in different cell types using a machine learning approach. We employed Support Vector Machine (SVM) learning algorithms, using Recursive Feature Elimination (RFE) that have improved performance for selection of gene signatures in comparison to other machine learning algorithms [35]. Initially the SVM-RFE was trained to iterate over the senescence-associated DEGs and decide which DEGs combinations are predicting the senescence state of a cell as previously defined by the WSA scoring algorithm. SVM-RFE computed combinations of genes and their relative contribution for predicting senescence score in each cell type, which we termed senescence-predicting coefficients (SPCs). Cell type-specific SPCs were extracted and reanalyzed for their similarities across cell types (Fig. 4 B, Supp. Table 2). Interestingly, the number of SPCs extracted per cell type represents less than 1% of total DEGs in each cell type, leaving only 662 SPCs in T2P, 193 in B cells, 83 in Fib, 46 in type I pneumocyte (T1P), 20 in CD8 T cell, 11 in AM, 9 in NK cells, 6 in End and ResBC, 4 in CD4 T cell, 3 in TBE, DC, EM and Mon cells, and 2 in SMC. Apparently, the number of genes that are necessary to identify senescence in a specific cell type varies from single genes to hundreds of genes. Low number of SPCs in some of the cell types might also indicate that SnCs selection algorithm is not equally effective in analyzing all cell types. Identification of unique cell type-specific patterns using SVM-RFE supports the existence of cell-type-specific senescence-associated signatures and allows their independent identification in a defined cell type.

### Integrative SenSeeQ workflow set to identify and quantify SnCs in PF and ILD

We then evaluated if SVM outperforms our previous analysis in identification of SnCs and their signatures in PF, ILD and normal lungs. The SVM algorithms were employed to re-predict the senescence state of cells per cell type. New SVM algorithm was designed to predict the senescence state using the SPCs extracted by SVM-RFE analysis. The lower number of SPCs in each cell type in SVM-RFE compared to the WSA set of genes (806 genes) advances the process of selection in terms of accuracy, efficiency and speed. To evaluate the performance of the new algorithm we assessed the presence of SRPs (evaluated by p value and quantity) in the identified cells in comparison with the ones found using WSA. The new SVM algorithm identified more SRPs in more cell types (Fig. 5 A), and with lower p values in most cases, compared to the SRPs previously found using the WSA (Fig. 5 A vs Fig. 3 A). The new SVM algorithm found 8 SRPs in AM compared to 6 in WSA, 8 SRPs in ResBC compared to non in WSA, 4 SRPs in End compared to non in WSA, 2 SRPs in B cell and CD8 cell compared to non in WSA, 2 SRPs in NK compared to 3 in WSA, 1 SRP in Fib and TBE compared to 4 and 3 (respectively) in WSA. However, the new SVM algorithm did not produce SRPs in DC, T2P and EM which were previously associated with 4, 2, and 1 SRPs in the WSA, respectively. Overall, the ability of both WSA and SVM algorithms to identify SRPs in specific cell types, e.g. AM, TBE, Fib and NK, reassures that the identified cells in these cell types are senescent and increases our confidence in the process of SnCs selection.

**Figure 5.**
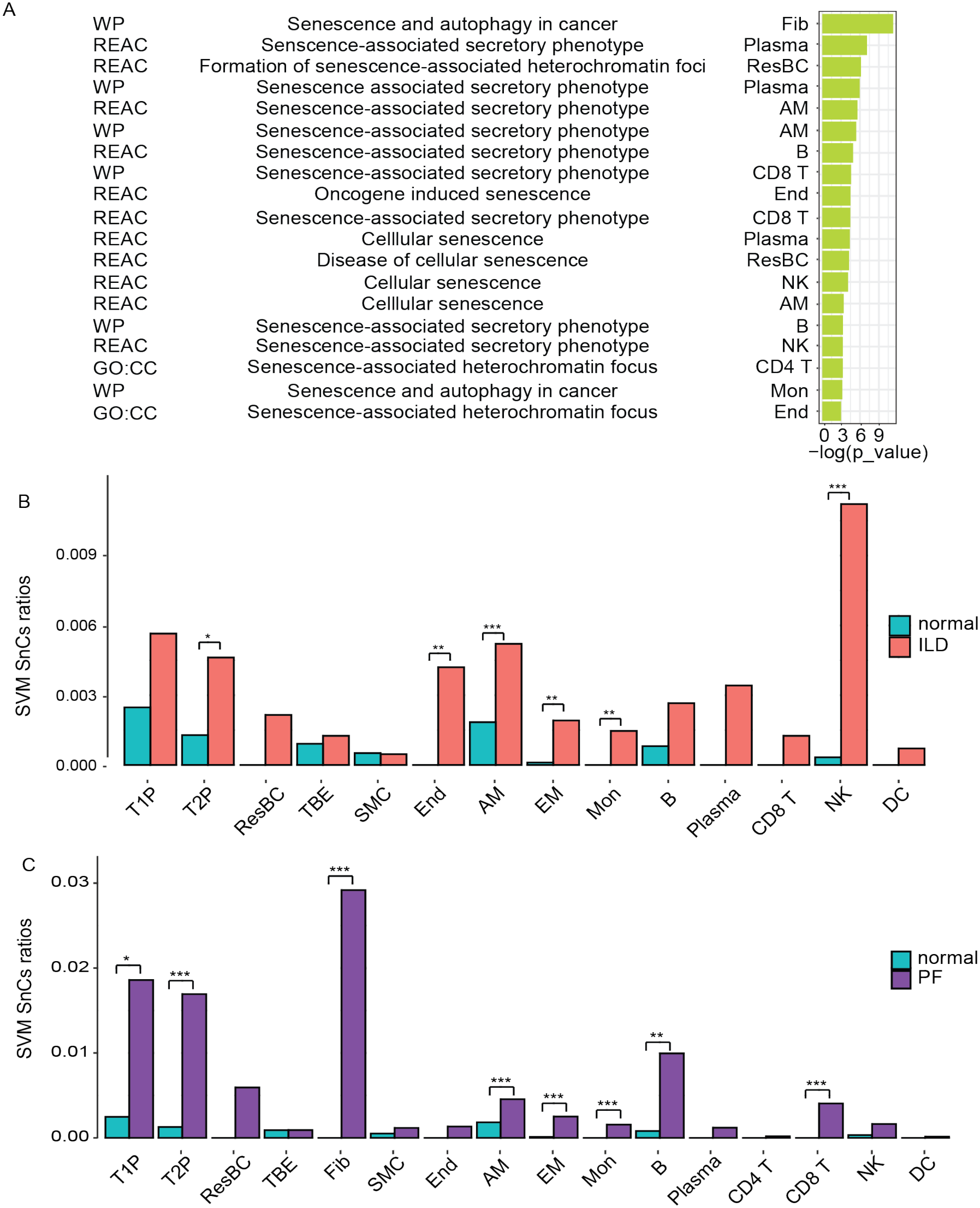
SVM SPCs predicts cell type specific senescence in ILD and PF. SVM algorithms were applied to produce predictions of senescence state in ILD and PF datasets. The figures display the cell type - specific SRPs and comparative analyses between ratios of SVM-SnCs in disease and normal cells. **A.** Horizontal bar plot presenting the −log p values of the SRPs across cell types. **B, C.** Comparisons of disease and normal SnCs ratios across cell types in ILD and PF datasets, respectively. P values were computed using Chi-squared test for ratios comparisons.

We then set to calculate SnCs ratios in ILD and PF compared to normal lungs using the SVM algorithm-identified SnCs. Comparisons of SVM-SnCs ratios of ILD vs. normal lungs demonstrate higher SnCs ratios in most examined cell types (Fig. 5 B). Ratios of senescent T2P, AM, EM and NK cells were significantly higher (Chi-square, p < 0.05) in ILD compared to normal lungs (Fig. 5 B). We then analyzed PF samples compared to normal lungs using the same approach. The SnCs ratios in T1P, T2P, AM, EM and B cells were significantly higher (Chi-square, p < 0.05) in PF compared to normal lungs (Fig. 5 C). Then, to evaluate the performance of the new SVM algorithm to predict senescent cells, we compared the SRPs in the WSA and the SVM per cell type. Consequently, we see that the WSA found SRPs associated with AM, DC, Fib, TBE, NK, EM, and T2P (ordered high to low number of SRPs, Fig 3 A), and the SVM found SRPs in AM, ResBC, End, Plasma cell, B cell, CD 8 T cell, NK, Fib, and TBE cells (ordered high to low number of SRPs, Fig 5 A). Both algorithms found that AM, Fib, NK, and TBE cells accumulate SnCs and produced SRPs, increasing the confidence that these cells are senescent. However, there were cell types that were associated with SRPs only by one of the algorithms, and thus with lower confidence that they are senescent. Overall, these results support SnCs accumulation in specific cell types in chronic lung pathologies, PF and ILD, compared to normal lungs and allow SnCs detection by the algorithms we developed.

We defined the merged algorithms as SenSeeQ program. SenSeeQ is a program designed to scrutinize and quantify SnCs in scRNA-seq datasets. SenSeeQ harnesses WSA scaling and ranking of cells by senescence score per cell type, and two consequential SVM algorithms. The first SVM-RFE algorithm extracts SPCs which best predict senescence per cell type. The second SVM algorithm predicts the senescence score of each cell based on its cell type specific SPCs and re-categorizes its senescence state based on whether its SVM-score surpassed the minimal WSA score for SnCs per cell type.

### SenSeeQ describes SnCs accumulation in scRNA-seq datasets of Pneumonia and lung Adenocarcinoma

To examine the performance of SenSeeQ in a different human lung database we used it to analyze Pneumonia, and lung Adenocarcinoma datasets. We first set to evaluate SenSeeQ performance on Pneumonia database that was integrated from 3 studies, two studies of normal lungs biopsies holding 41,356 cells from 13 controls, and one Pneumonia study holding 15,921 cells from 13 patients (Supp. Fig. 5 and Table 1). In the Pneumonia dataset SenSeeQ identified 4 cell types which contained cell subsets associated with SRPs (AM, CD8 T cell, EM and T2P, Fig. 6 B). It then calculated SnCs ratios for all the cell types that were present in the database and found significantly higher SnCs ratios in AM and TBE cells in normal samples compared to Pneumonia (Fig. 6 C). Higher SnCs ratios in normal vs. Pneumonia samples might suggest that the abundance of SnCs is reduced in Pneumonia lungs, a phenomenon that fits the acute nature of Pneumonia. Furthermore, none of the cell type specific SPCs included CDKN2A, a key marker in the WSA that is associated with chronic progression (persistent) states of cellular senescence.

**Figure 6.**
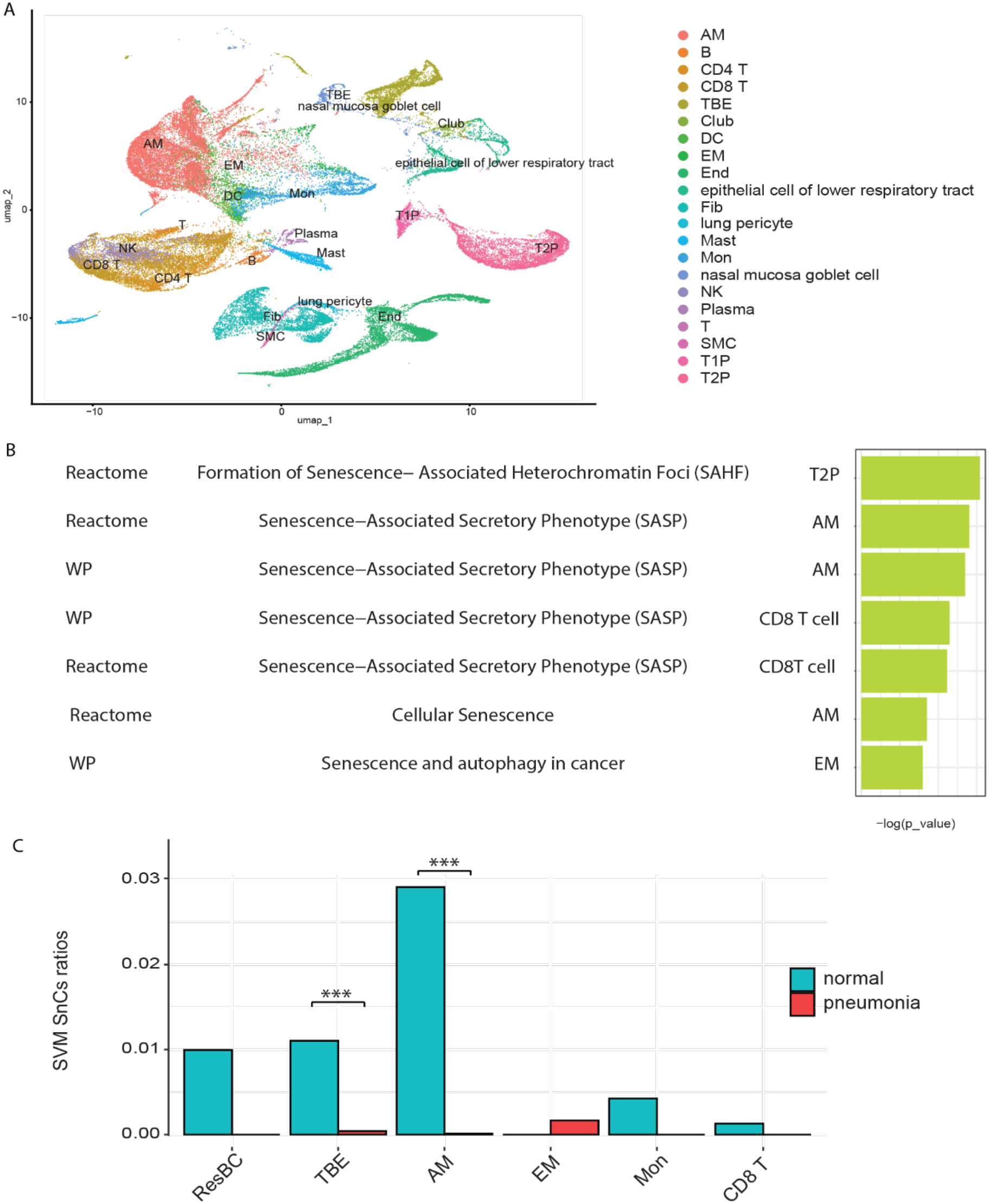
SVM SPCs predicts cell type specific senescence in Pneumonia. SVM algorithms were applied to produce predictions of senescence state in pneumonia integrated dataset containing both normal and pneumonia samples. The figures display the cell type - specific SRPs and comparative analyses between ratios of SnCs in disease and normal cells. **A.**UMAP plot of integrated Pneumonia and healthy scRNA-seq datasets labeled by cell type.. **B.** horizontal bar plot presenting the −log p values of the SRPs found within each of the cells. **C.** comparisons of disease and normal senescent cell ratios across cell types. P values were computed using Chi-squared test for ratios comparisons.

The lung adenocarcinoma database was integrated from 3 studies, one study with both normal and lung adenocarcinoma samples, comprised of 7,046 cells from 4 controls and 16,006 cells from 8 patients diagnosed with lung adenocarcinoma. One study with only normal lung samples comprised of 27,687 cells from 7 controls, and another study with only lung adenocarcinoma samples comprised of 24,898 cells from 3 patients (Supp. Fig. 6 and Table 1). Consequently, we have assembled total of 34,733 normal cells, and 40,904 cells originating from lung adenocarcinoma lesions. We found only two cell types associated with SRPs, AM and T2P (Fig. 7 B). However, AM were associated with relatively high number of 8 SRPs, including “*Oncogene Induced Senescence*”, reliably reflecting their progenitor background and indicating their substantial contribution to total senescence burden in lung adenocarcinoma. Additionally, we do repetitively find higher SnCs ratios in cells originating from lung adenocarcinoma. We found significant higher SnCs ratios in T2P, End, mast cells, and CD8 T cell (Fig. 7 C). These results indicate higher senescence burden in lungs with adenocarcinoma.

**Figure 7.**
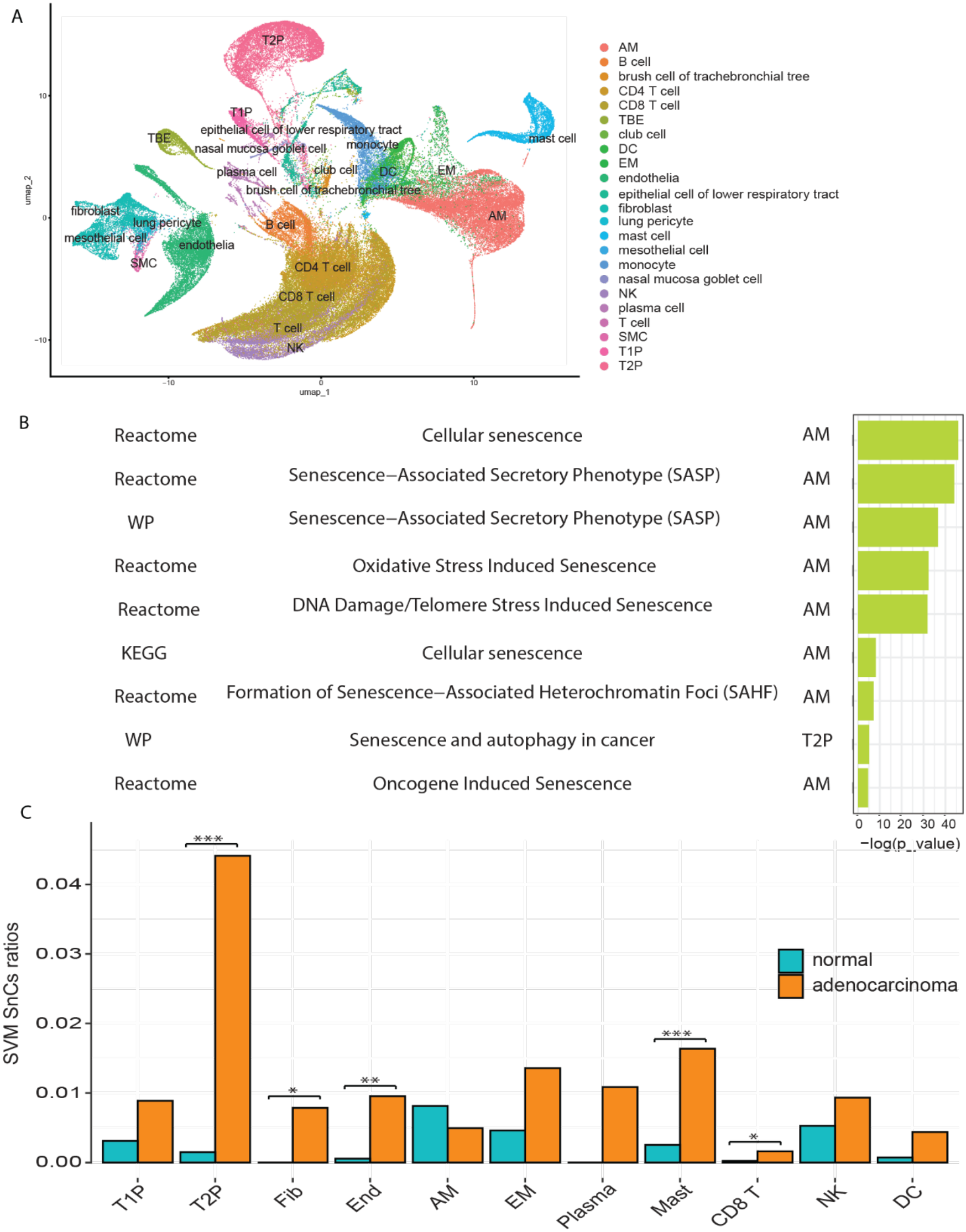
SVM SPCs predicts cell type specific senescence in lung Adenocarcinoma. SVM algorithms were applied to produce predictions of senescence state in Adenocarcinoma integrated dataset containing both normal and adenocarcinoma samples. The figures display the cell type - specific SRPs and comparative analyses between ratios of SnCs in disease and normal cells. **A.** UMAP plot of integrated lung Adenocarcinoma and healthy scRNA-seq datasets labeled by cell type.. **B.** Horizontal bar plot presenting the −log p values of the SRPs found within each of the cells. **C.** Comparisons of disease and normal senescent cell ratios across cell types. P values were computed using Chi-squared test for ratios comparisons.

To understand if our approach can be applied on the datasets derived from different species, we applied SenSeeQ on mouse scRNA-seq of mouse lung fibrosis development (Supp. Fig. 8). Because of the low number of cells in each cell type, we used an estimation of 10% SnCs per cell type. Consistent with the findings in human lung pathologies, SenSeeQ identified a significant increase in the proportions of SnCs among alveolar epithelial cells in fibrotic mouse lungs. Ciliated cells, macrophages, monocytes and dendritic cells also exhibited a marked increase in SnCs proportions. In contrast to the findings in human data, we observed a higher proportion of senescent endothelial cells in control mouse lungs compared to the fibrotic ones. Together, these findings support the applicability of SenSeeQ to both human and murine scRNA-seq datasets, highlighting its utility across species and disease models.

### Finetuned SenSeeQ identifies SnCs in snRNA-seq datasets of human brain aging

To evaluate the applicability of SenSeeQ across different organs and sequencing platforms, we adapted and applied the framework to human brain aging snRNA-seq dataset comprising of 268,361 nuclei (Fig. 8 A). The integrated dataset included four independent studies, three publicly available from the Gene Expression Omnibus (GSE185553, GSE199243, GSE268609 [37–40]), and the McBrad study obtained through the AD Knowledge Portal [37]. Samples were grouped into six cohorts: healthy individuals aged 20-59 years (52,880 nuclei), healthy individuals aged ≥ 60 (121,537 nuclei), Super Agers (SuperAger) aged ≥ 86 (21,158 nuclei), individuals ≥ 80 with preclinical cognitive diagnosis with intermediate pathology (PCDIP, 21,579 nuclei), individuals aged ≥ 77 with Progressive Supranuclear Palsy (PSP, 10,704 nuclei), and individuals aged ≥ 70 diagnosed with Alzheimer’s disease (AD, 40,503 cells), (Supp. Fig. 7 and Table 1). Because CDKN2A expression is less consistently detected than CDKN1A in snRNA-seq data, we hypothesized that incorporating an additional score for CDKN2A-expressing nuclei could improve the representation of cellular senescence. We therefore modified the WSA to conditionally increase the senescence score of CDKN2A-expressing nuclei in snRNA-seq datasets. Following this adjustment, SVM-based classification was used to predict the senescence state of individual nuclei within each cell type, and ORA identified SRPs in Neurons, Oligodendrocytes, Astrocytes, Microglia and oligodendrocyte progenitor cells (OPCs) (Fig. 8 B). The resulting SVM-classified SnCs fractions showed an overall increase across cohorts representing advanced age and age-associated neurological pathologies (Fig. 8 C). Notably, for most cell types, the proportion of SnCs in AD remained within the range observed in the healthy aging cohort. In contrast, microglia from AD cohort exhibited the highest SnCs proportion among all examined cohorts, indicating a distinct enrichment of the senescence-associated state in AD microglia.

**Figure 8.**
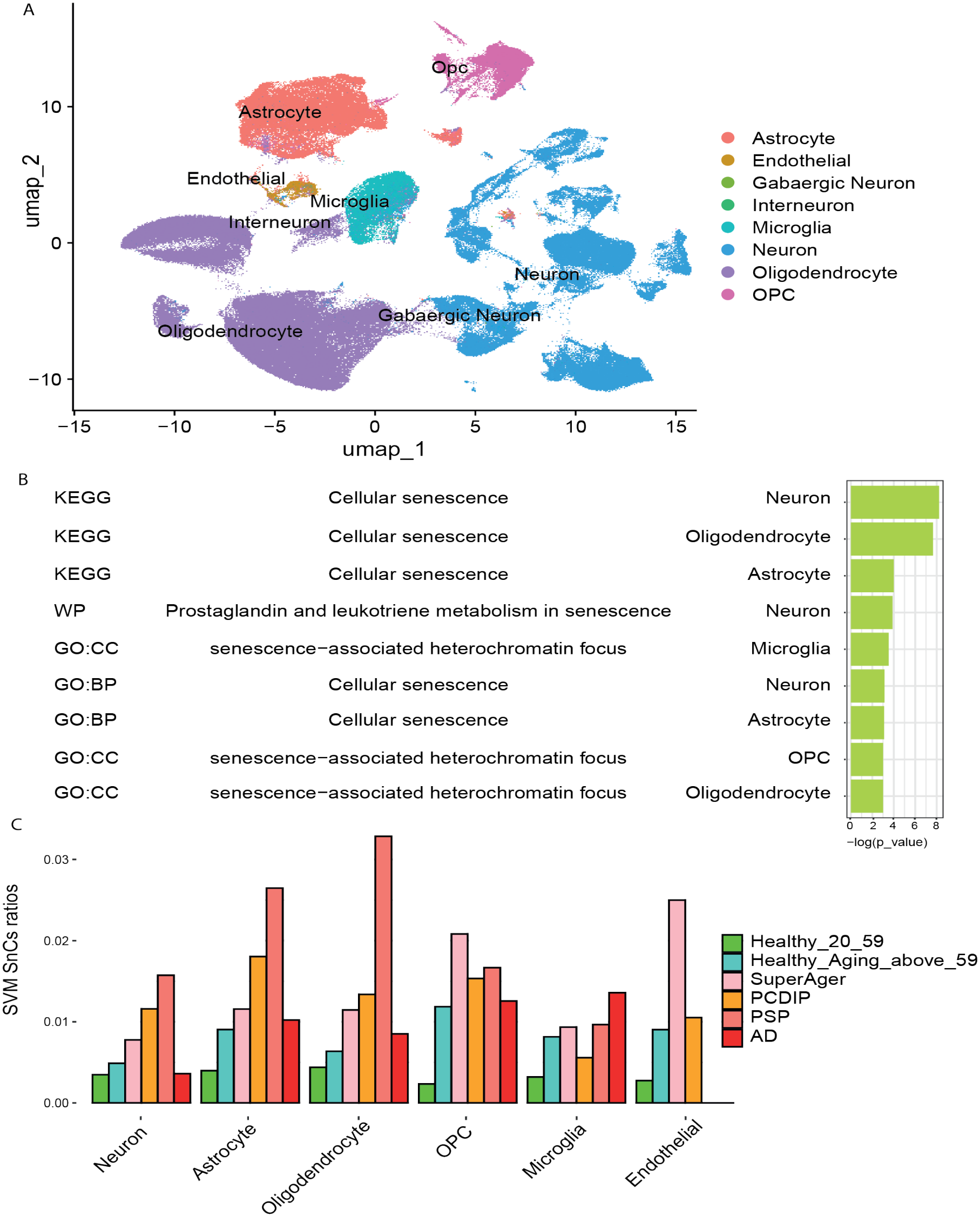
SVM SPCs predicts cell type specific senescence in snRNA-seq data of human brain aging. SVM algorithms were applied to produce predictions of senescence state in human brain cells integrated from datasets containing brain samples from various health conditions across different ages. The figures display the cell type - specific SRPs and comparative analyses between ratios of SnCs in disease and normal cells. **A.** UMAP plot of integrated lung Adenocarcinoma and healthy scRNA-seq datasets labeled by cell type. **B.** Horizontal bar plot presenting the −log p values of the SRPs found within each of the cells. **C.** Comparisons of disease and normal senescent cell ratios across cell types. P values were computed using Chi-squared test for ratios comparisons. Significant differences (p value < 0.05 ‘*’, p value < 0.005 ‘**’, p value < 0.0005 ‘***’) were documented in the following comparisons: Neuron: Healthy_20_59 vs. Healthy_Aging_above_59 (*), SuperAger, PCDIP, and PSP (***). Healthy_Aging_above_59 vs. SuperAger (**), PCDIP and PSP (***). SuperAger vs. PCDIP and AD (*), PSP (***). PCDIP vs.AD (***). PSP vs. AD (***). Astrocyte: Healthy_20_59 vs. Healthy_Aging_above_59, SuperAger, PCDIP, PSP and AD (***), Healthy_Aging_above_59 vs. PCDIP and PSP (***). SuperAger vs. PCDIP (*), PSP (***). PCDIP vs. AD (***), PSP vs. AD (***).Oligodendrocyte: Healthy_20_59 vs. Healthy_Aging_above_59 (*), SuperAger, PCDIP, PSP and AD (***). Healthy_Aging_above_59 vs. SuperAger, PCDIP and PSP (***), and AD (**). SuperAger vs. PSP (***), and AD (*). PCDIP vs. PSP and AD (***). PSP vs AD (***). OPC: Healthy_20_59 vs. Healthy_Aging_above_59, SuperAger, PCDIP, PSP and AD (***). Healthy_Aging_above_59 vs. SuperAger (*), and AD (***). SuperAger vs AD (*). Microglia: Healthy_20_59 vs. AD (*). Healthy_Aging_above_59 vs. AD (*). PCDIP vs AD (*). Endothelial: Healthy_20_59 vs. SuperAger (*). SuperAger vs. PSP and AD (*).

## Methods

### Data collection

Single cell RNA sequences (scRNA-seq) data comprising human lung samples of healthy and disease lungs was downloaded as a single h5ad file from the publicly available repository of Human Lung Cell Atlas (HLCA, https://data.humancellatlas.org/hca-bio-networks/lung/atlases/lung-v1-0, [36]) under “HLCA-full”, and subset into smaller datasets under criteria of disease and origin of study. We reconstructed separate smaller datasets of Pulmonary Fibrosis (PF), Interstitial Lung Disease (ILD), pneumonia, and lung adenocarcinoma, separately integrated with normal cells from healthy donors (see Supp. Table 1 for datasets/studies annotations and cells counts). To demonstrate the broader applicability of SenSeeQ, we applied it to an independent scRNA-seq dataset from a mouse model of lung fibrosis development reported by Strunz et. al. [28] (Supp. Fig. 8). Similarly with snRNA-seq datasets of human brain, we downloaded and integrated the Mc-Brad study from the AD portal [37], and 3 publicly available studies deposited in the gene omnibus database under GSE185553, GSE199243, GSE268609 [37–40]. The coherence of the new assembly of datasets was visually evaluated on UMAPs (Fig. 1 A, 6 A, 7 A and 8 A.). The colocalization of similar cell types’ coordinates vs. separation of studies was assessed. Studies with samples containing cell types that did not coincide with the same cell types in the integrated dataset were excluded from the integrated dataset to avoid batch effects.

### Programatics

SenSeeQ was developed using R 4.4.1 and Rstudio 2025.05.0. Core packages used are: “Seurat”, “SeuratDisk”, “AnnotationDbi”, “org.Hs.eg.db”, “org.Mm.eg.db”, “dplyr”, “rbioapi”, “EnhancedVolcano”, “gprofiler2”, “Matrix”, “ggpubr”, “e1071”, “caret”, “foreach”, “stringr”. Reproduceable R script is in supplementary files.

### Detection of SnCs

SnCs evaluation was performed by a combination of algorithms. First, weighted senescence algorithm (WSA) was applied using genes found in KEGG and Reactome “CS” pathways (“hsa04218”, “R-HSA-2559583”, respectively), and SenMayo gene set [32]. Considering CDKN1A and CDKN2A are two hallmark features of cell cycle arrest, and presumably CS, we decided to preferably scale their presence with additional scoring to create sum of cyclins (Sum_CDKNs), and the rest of the genes were scored using AddModelScore [43]. For snRNA-seq datasets we added additional weight to CDKN2A expression as we observed it better represent cellular senescence. However, existence of both CDKN2A and CDKN1A granted the highest potential WSA scoring.

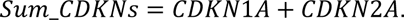

If a cell’s Sum_CDKNs is zero, then we assign one to its Sum_CDKNs. In snRNA-seq, if a cell expresses CDKN2A, then Sum_CDKNs receives the highest ranked Sum_CDKNs plus the expression value of CDKN2A. If a cell expresses both CDKN2A and CDKN1A, then Sum_CDKNs receives the highest ranked Sum_CDKNs plus the expressions’ values of CDKN2A and CDKN1A. Eventually, prioritizing cells expressing CDKN2A and/or CDKN1A, respectively.

The WSA creates a senescence score by multiplication of Sum_CDKNs and module score of senescence related genes, as follows:

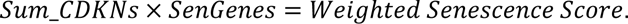

To reliably characterize most SnCs, we categorically separate cells by senescence scores. The highest 1% percentile of cells were categorized as “High” confidence SnCs, the cells with senescence score equal or lower than zero were categorized as “Low”, and the rest of the cells as “Medium”. Afterwards, we performed differential expressions of genes (DEGs) followed by pathways analysis.

Second, we applied combination of Supporting Vectors Machine (SVM) algorithms to first select significantly predicting genes (SPCs) out of the WSA “High” senescence cells’ DEGs using recursive feature elimination (RFE). Then, followed a second SVM algorithm to binarily determine if a cell is senescent or not using the SPCs. In the process of RFE multiple combinations of DEGs sets were randomized to extract the fittest set of genes (SPCs) with highest area under the curve (auc), that best predicts the WSA scores of each cell type. To build these SVM algorithms, we used “e1071” library and

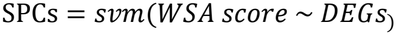

with kernel = “radial”, type = “eps-regression”, probability = TRUE, na.action = na.omit. Results of RFE – SPCs of each cell type are in Supp. Table 2. Then, to binarily predict the senescence state of a cell we formulated SVM model based on the cell type specific SPCs as follows

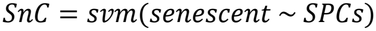

with type=’C-classification’, kernel=’radial’.

### Statistics

WSA senescence scores of SnCs from normal, ILD and PF, Pneumonia and Adenocarcinoma lungs were compared using “pairwise.wilcox.test” with Bonferroni p.adjust method for multiple comparisons and displayed as box plot using “ggplot2” library. Senescence scores were normalized to total number of cells derived from each donor per cell type and across samples (normal, ILD or PF, respectively).

Test of proportions using the Chi-squared test statistics was applied to compare ratios of SnCs using “prop.test” function from “stats” library and displayed in bar plots using “ggplot2” library.

### Pathways Analysis

On purpose of validation and characterizing the selected population of cells, highest ranked SnCs were subject to differential expression of genes followed by pathways analysis. Over Representation Analysis (ORA) was initially carried out using “clusterProfiler” and “gprofiler2” with upregulated DEGs (p_val_adj < 0.05, avg_log2FC > 0.25). Similarly, enrichment analyses were carried out using “DOSE” library with decreasing order of positive to negative log2FC of all DEGs with p_val_adj < 0.05. All pathways related to “senescence” were marked and highlighted in the corresponding plots.

“GSVA” package was used to rank selected SnCs populations by their compatibility to selected senescence related pathways (SRPs) found in Gene Ontology (GO), KEGG and Reactome databases, as well as a “unified_sen_score” that is the manifestation of the sum of all 11 selected SRPs.

## Discussion

We identified cell type-specific senescence signatures, defined by senescence predicting coefficients (SPCs), across a broad spectrum of human lung pathologies, revealing substantial heterogeneity in the transcriptomic features underlying cellular senescence (CS). An evaluation of 14 distinct senescence-related pathways (SRPs) across the KEGG, Reactome, GO, and SenMayo databases revealed that cell-type-unique molecular features significantly outweigh shared ones, suggesting that CS is a dynamic, context-specific process rather than a single, universal program. Using this approach we have identified that alveolar macrophages (AMs), elicited macrophages (EMs), respiratory basal cells (resBC), endothelial cells (End), Plasma cells, B cells, CD8 and CD4 T cells, natural killer cells (NKs), fibroblasts (Fibs), tracheobronchial epithelial cells (TBE), and type 2 pneumocyte (T2P) cells become senescent in lung diseases. We evaluated the relative contribution of each of these cell types to the senescence burden in the lungs and found that AMs are the predominant senescence-enriched cell type across all samples both in terms of upregulated “senescence related pathways” (SRPs) and consistency across studies. In addition, TBE, T2P and CD8 T cells produced SRPs in two out of the 4 studies, suggesting these cell types become senescent across different pathologies. These data indicate that the complex of senescence-related features, the ‘senotype’, is composed of sub-pathways tailored to a specific cell type and disease etiology. This finding underscores a critical need for moving away from the pursuit of universal markers toward the use of cell-type specific signatures that can decipher the inherent heterogeneity of CS across various tissues and clinical contexts.

In the lung, AMs emerged as the primary source of senescence-promoting signatures, exhibiting the broadest spectrum of SRPs. This finding suggests that senescence in AM is a central component of senescence burden during fibrotic lung diseases. Therefore, our methodology provides the ability to identify the cell type that contributes most profoundly to senescence burden in a specific tissue and disease. The broad spectrum of SRPs observed in AMs might indicate that these cells act as central nodes of accumulation of senescent cells in the lungs, potentially orchestrating the ‘senescence-amplifying environment’ seen in fibrotic and oncogenic states. This cell-type specific CS identification challenges the prevailing dogma that relies on universal markers across cell types, revealing instead that CS transcriptome is a combination of discrete sub-pathways tailored to a specific cell type. It is also challenging the efficacy of universal curated senescence signatures in detecting senescence in heterogeneous or rare cell populations.

The cell type specific approach revealed differences between lung pathologies in CS burden in different cell types. While SenSeeQ Support Vector Machine (SVM) algorithm detected higher senescent AMs ratios in PF and ILD, it identified significantly lower ratios of senescent AMs in COPD compared to normal lungs. This counterintuitive finding aligns with previous observations in Asthma-COPD patients, where AM senescence was described as a complex, dynamic process that is reduced in these patients [31, 44]. We propose that AMs in the COPD environment undergo intensive cycles of recruitment and renewal, which effectively ‘dilute’ the senescent pool with younger precursors. In this pathology senescence was identified in other cell types, like Monocytes and B cells. The distinct absence of CDKN2A expression in acute pneumonia compared to its prevalence in chronic lung pathologies suggests that the molecular machinery of CS is specifically engaged based on the duration and nature of inflammatory triggers. Beyond pulmonary pathology, these findings suggest a universal framework for deciphering the cellular heterogeneity that distinguishes aging and chronic disease states.

To further evaluate the applicability of SenSeeQ across different tissues and sequencing platforms, we extended our analysis to human brain snRNA-seq datasets. SenSeeQ identified senescence associated transcriptional signatures across neurons, oligodendrocytes and astrocytes with an overall increase in the proportion of SnCs across aging and pathological cohorts. These findings are consistent with accumulating evidence implicating CS in brain aging and neurodegeneration, particularly in glial populations [45–47]. Notably, the identification of CS signatures in post mitotic neurons suggest that SenSeeQ may capture senescence-like transcriptional states beyond the conventional definition of proliferative arrest. Pathway enrichment analysis further revealed cell type-specific molecular characteristics, including *prostaglandin and leukotriene metabolism in senescence* in neurons and *senescence-associated heterochromatin focus* in microglia, oligodendrocyte and oligodendrocyte progenitor cells (OPCs). These observations suggest that senescence-associated states in the brain may involve distinct inflammatory, metabolic, and chromatin remodeling processes. In particular, prostaglandins and leukotrienes are lipid derived inflammatory mediators of arachidonic acid metabolism, linking our findings to emerging evidence of altered lipid metabolism in brain senescence. Dysregulated fatty acid and cholesterol metabolism, together with lipid droplets accumulation, has been implicated in cellular stress responses, neuroinflammation, and senescence-associated phenotypes in aging and neurodegenerative disorders [12, 13, 45, 48]. Interestingly, although the proportions of senescence-associated nuclei in most AD cell types remained within the range observed in healthy aging, microglia exhibited the highest senescence-associated fraction among all cohorts. This observation is consistent with previous reports identifying enhanced microglial senescence in AD, associated with amyloid pathology, impaired phagocytic activity, and altered lipid metabolism [45, 48–50]. Collectively, the demonstration that CS signatures are specifically dictated by the cell type and its triggers highlights the inherent heterogeneity of the senescent phenotype and underscores the challenges associated with developing universal methods for SnCs identification and detection.

The applicability of SenSeeQ extends beyond human datasets, as demonstrated by its application to a murine scRNA-seq dataset of experimentally induced lung fibrosis [28]. Consistent with our findings in human lung pathologies, SenSeeQ identified increased SnC accumulation in cells derived from fibrotic mouse lungs, including alveolar and ciliated epithelia, macrophages, monocytes and dendritic cells. Collectively, these findings highlight the adaptability of SenSeeQ to variations in dataset size and cellular representation, extending its utility from large-scale human transcriptomic atlases to smaller, experimentally derived animal datasets.

The established tools such as SenMayo [32], SenePy [34], or SenFlag [33], identify SnCs using a validated gene set primarily centered on bone and adipose tissues or weighted transcriptomic signatures to find universal and cell-type-specific markers, respectively. However, SenSeeQ detects cell type specific senescence-identifying features using SVM. Another SVM-supported approach, SenCID [35], utilizes machine learning to categorize cells into six major “senescence identities”. Contrarily, SenSeeQ employs a dual-methodological framework integrating standard weighted scores (WSA) with SVM-based learning to resolve “fitness” issues in different cell lineages, that standard scoring often misses. Most notably, while these other programs typically focus on a monolithic senescence state, SenSeeQ enables decoding of context-dependent “senescence related pathways” (SRPs), allowing it to identify signatures of CS specifically dictated by the disease.

SenSeeQ integrates weighted transcriptomic scoring with iterative learning to decode cell-type-specific CS signatures. This dual-methodological approach addresses the fundamental challenge of CS heterogeneity by resolving specialized sub-pathways that universal biomarkers often fail to capture. Our base assumptions were that CS signatures should be similar within related transcriptomes of the same cell type, and that cells expressing Cyclin Dependent Kinase Inhibitors (CDKNs), CDKN1A and CDKN2A, are more likely to be senescent than cells not expressing these features. Together with the expressions of other curated senescence related features, SenSeeQ is adding additional weighted scores to cells expressing either or both CDKNs to compute cell-type-specific WSA scores. Afterwards, SenSeeQ exploits SVM-RFE to extract senescence predicting coefficients (SPCs), which we consider as cell type-specific senescence signatures. By iteratively refining these signatures, SenSeeQ provides a scalable framework to define SnCs across diverse clinical and pathological contexts.

Despite the conceptual advance provided by SenSeeQ, we recognize several technical limitations, primarily concerning the ‘fitness’ of certain cell populations for senescence detection. Our analysis revealed that cell types such as B and CD8-T cells only yielded SRPs through SVM-based learning, suggesting that standard weighted scores (WSA) may be inadequate for capturing signatures in these highly heterogeneous lineages. Conversely, the failure of DC and EM populations to yield SVM-driven SRPs implies that their transcriptomes may lack the internal homogeneity required for machine-learning-driven extraction at this resolution or they may lack senescence-related features. While these limitations warrant a cautious approach to interpreting signatures in these specific cell types, they do not undermine our primary findings regarding the ability of SenSeeQ to identify SnCs in most of the specific cell populations and the contribution of senescent AMs to senescence burden in lung diseases.

In conclusion, SenSeeQ provides a high-resolution map of the cell-type-specific landscape of lung senescence, confirming that vast heterogeneity is a fundamental biological property rather than a technical hurdle. By identifying distinct sub-pathways our work allows to move CS identification beyond universal biomarkers, like p16 and p21, which might be inconsistently expressed across different tissues and cell types [31, 34, 44, 51–53]. By leveraging SVM algorithms SenSeeQ aims to detect cell type -specific CS features. Future research will leverage on these specialized signatures to design precision senotherapies capable of selectively eliminating detrimental cell populations such as those orchestrating fibrotic or oncogenic environments while sparing the ‘physiological’ senescent cells required for wound healing, tissue homeostasis and regeneration.

## Supporting information

Supp SenSeeQ

## Acknowledgments

We thank all the members of Krizhanovsky lab for helpful discussions. The results published here are in whole or in part based on data obtained from the AD Knowledge Portal (https://adknowledgeportal.org). The data available in the AD Knowledge Portal would not be possible without the participation of research volunteers and the contribution of data by collaborating researchers. V.K. was supported by grants from the European Research Council (856487), from the Israel Science Foundation (1626/20), VATAT POC program, Israel Ministry of Health, Weizmann - Nella and Leon Benoziyo Center for Neurological Diseases, Weizmann - Sagol Center for Research on the Aging Brain, The Howard and Janet Rothenberg Pack Center for Research on Injury and Regeneration, Weizmann SABRA - Yeda-Sela - WRC Program, the Estate of Emile Mimran, and The Maurice and Vivienne Wohl Biology Endowment, Barry Sherman Institute for Medicinal Chemistry and Moross Integrated Cancer Center. V.K. is the Director of EKARD Institute for Cancer Diagnosis Research.

## Notes

### Competing Interest Statement

The authors have declared no competing interest.

