## Supplementary material for "SenSeeQ reveals the heterogeneity of cellular senescence via cell-type-specific machine learning": Supp SenSeeQ

Supp. Fig. 1

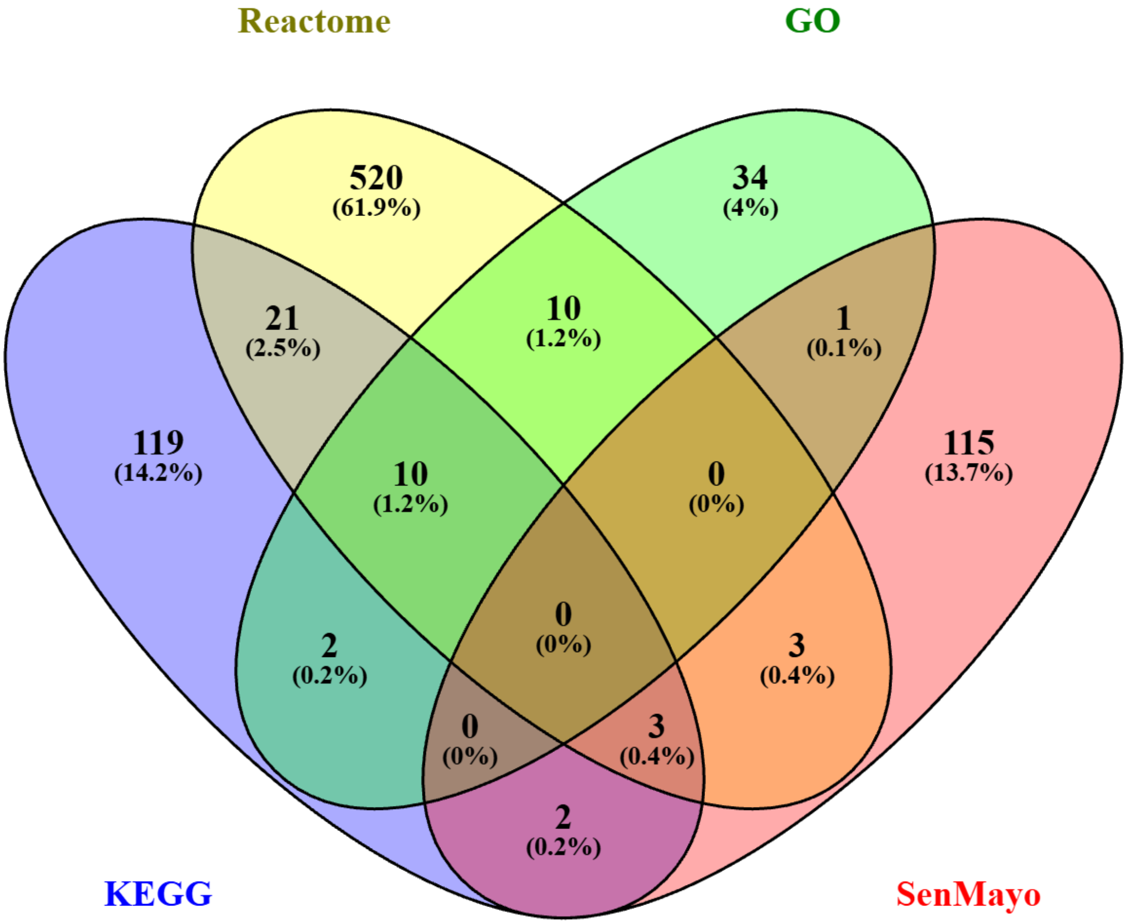


Supp. Fig. 1. Venn diagram showing the intersection between gene sets of cellular senescence from KEGG (hsa04218), Reactome (R-HSA-2559583), GenOntology(GO:0090398) and SenMayo. The plot was produced using the online tool from Oliveros, J.C. *(2007-2015) Venny. An interactive tool for comparing lists with Venn's diagrams.* https://bioinfogp.cnb.csic.es/tools/venny/index.html\

Supp. Fig. 2

**Cell types percent**

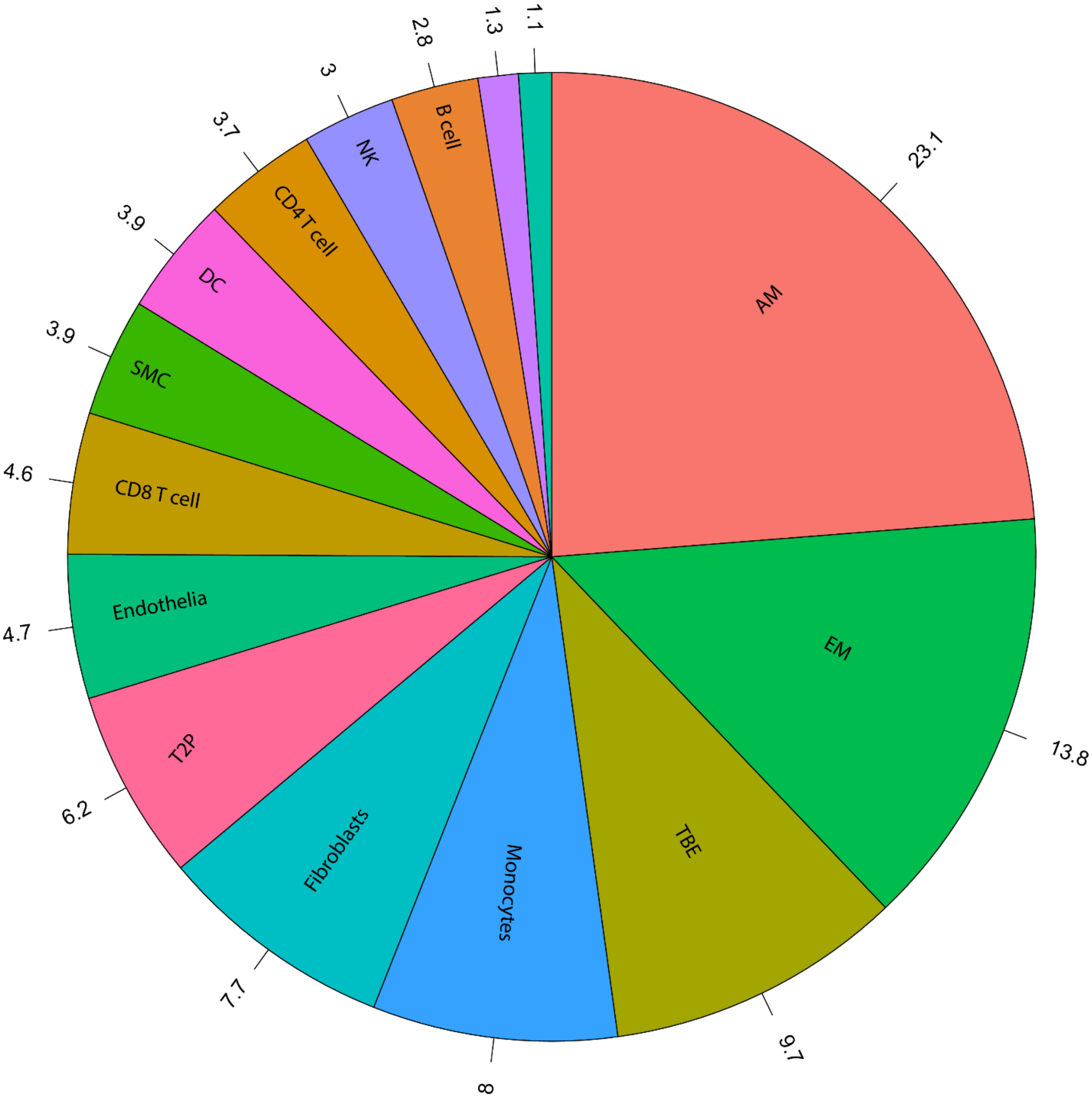



Supp. Fig. 2. The Pie-chart shows the cells composition in normal, PF and ILD samples. The numbers represent the average cell ratios in these datasets.

Supp. Fig. 3

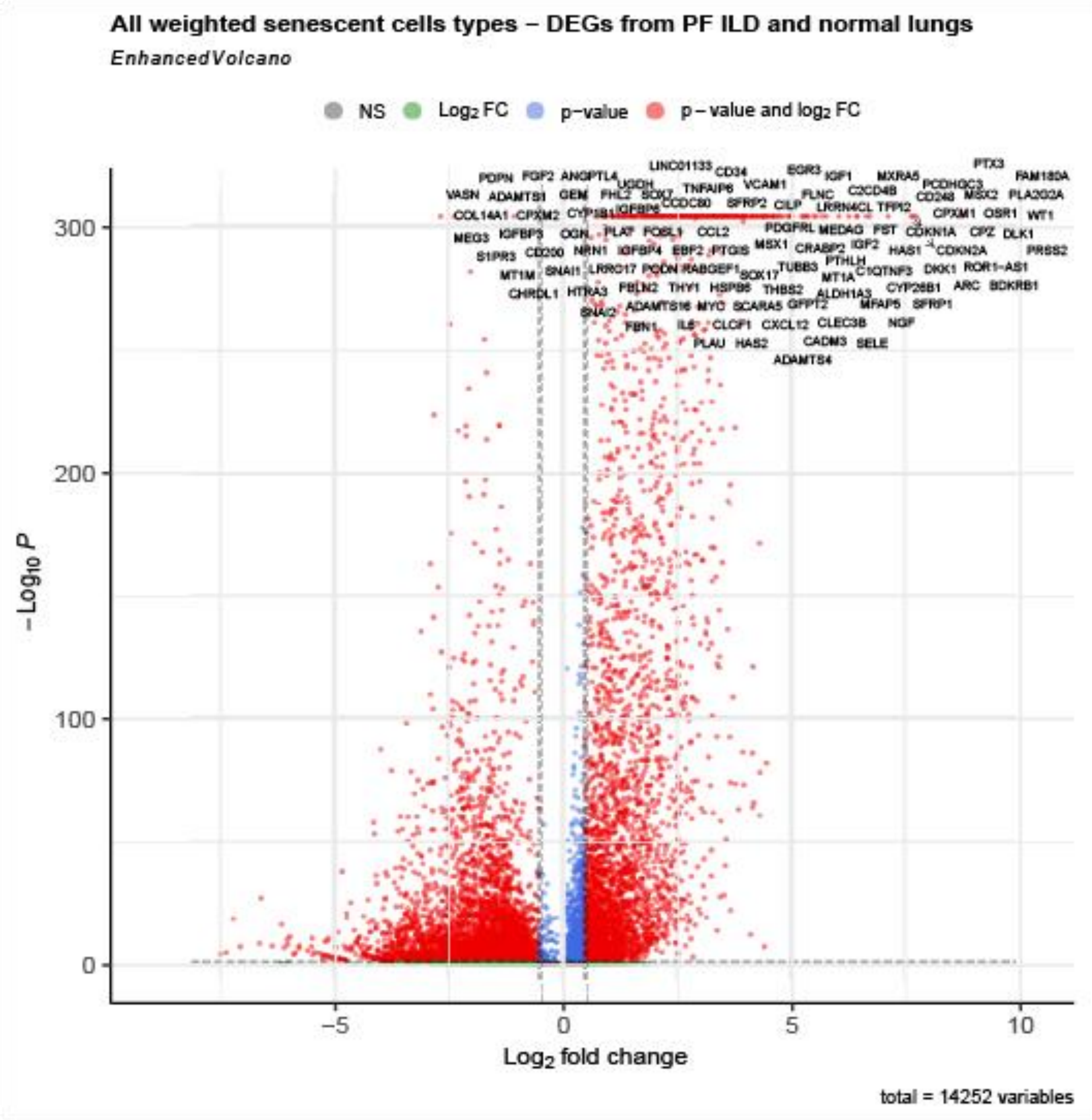



Supp. Fig. 3. Volcano plot shows global “High” senescence-related DEGs. WSA scores were assigned unanimously to all cells across all cell types. Cells were assigned “High” senescence if their WSA score was higher than the $99^{th}$ percentile of all cells. The p value adjusted (padj) and Log 2 fold change (Log2FC) limits were set to padj < 0.05 and Log2FC > |0.5|). The labels of genes names are from all DEGs with the lowest padj < $1^{st}$ percentile and log2FC > $99^{th}$ percentile (senescence – associated – upregulated - global DEGs).

Supp. Fig. 4

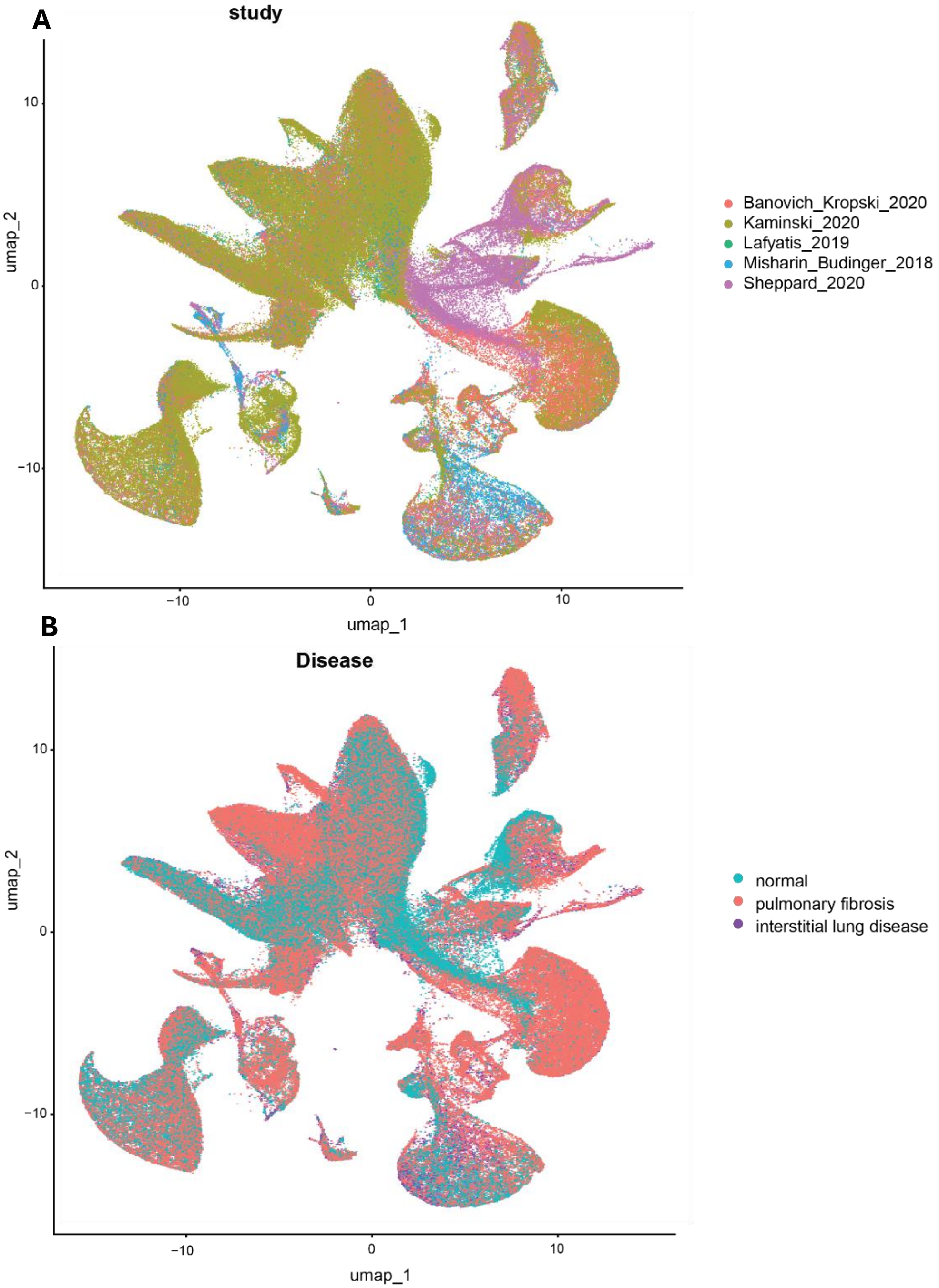



Supp. Fig. 4. UMAP plots illustrate the coordinates of cells integrated from different studies of PF, ILD and normal lungs scRNAseq datasets. A. The UMAP plot illustrates cell distribution based on their study of origin. B. The UMAP plot illustrates cell clustering according to the lung status of the source samples.

Supp. Fig. 5

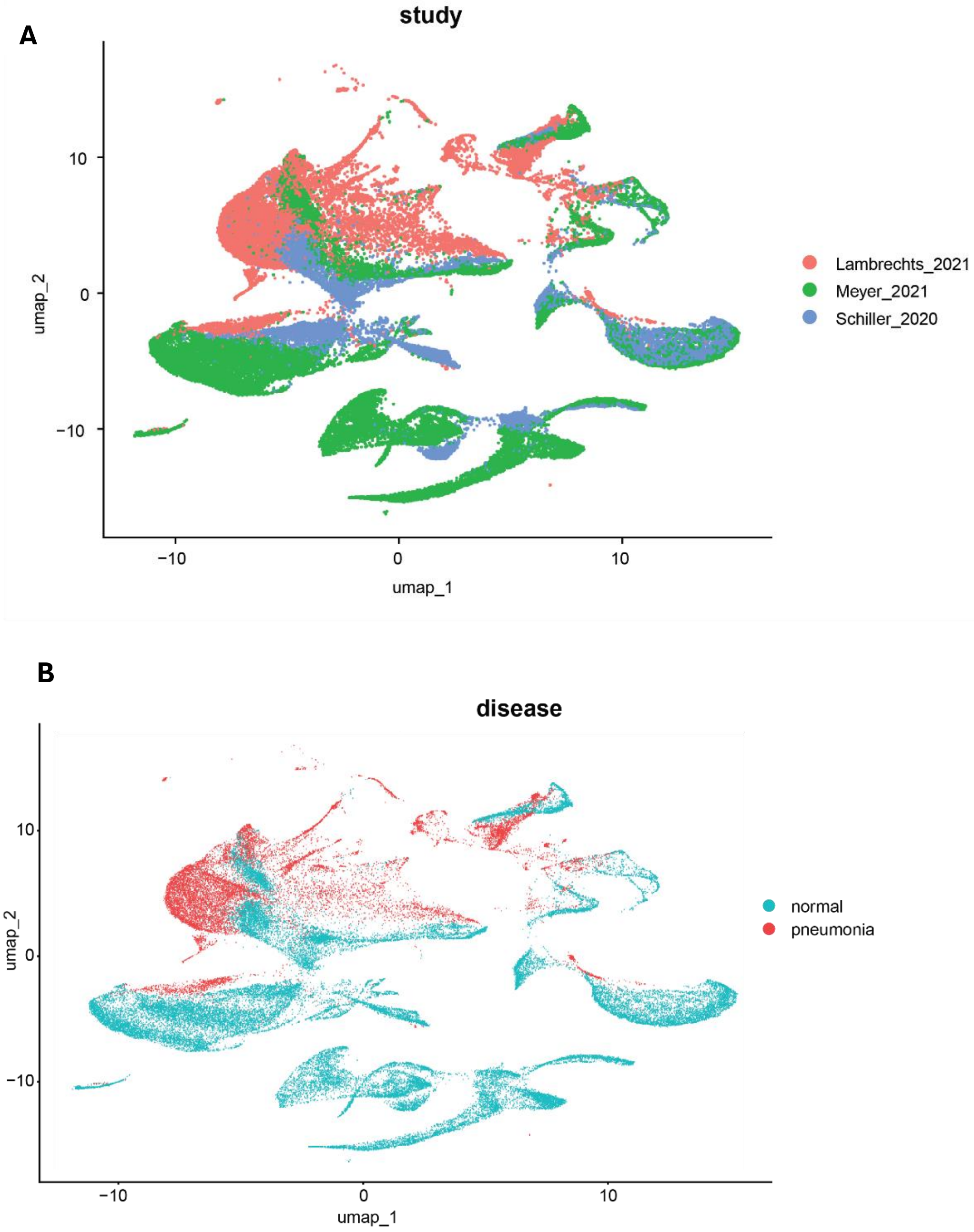



Supp. Fig. 6. UMAP plots illustrate the coordinates of cells integrated from different studies of Pneumonia and normal lungs scRNAseq datasets. A. The UMAP plot illustrates cell distribution based on their study of origin. B. The UMAP plot illustrates cell clustering according to the lung status of the source samples.

### Supp. Fig. 6

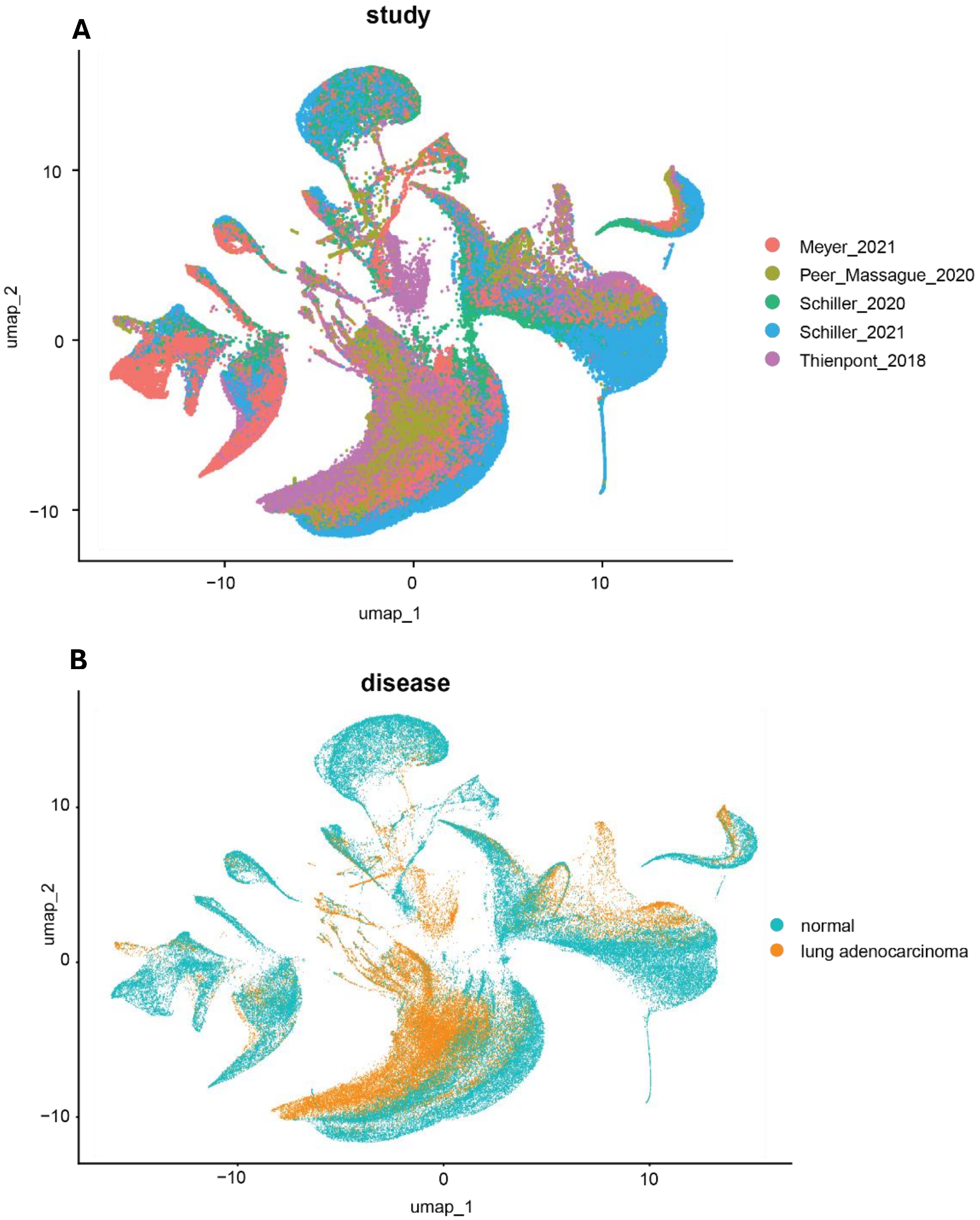



Supp. Fig. 6. UMAP plots illustrate the coordinates of cells integrated from different studies of lung adenocarcinoma and normal lungs scRNAseq datasets. A. The UMAP plot illustrates cell distribution based on their study of origin. B. The UMAP plot illustrates cell clustering according to the lung status of the source samples.

Supp. Fig. 7

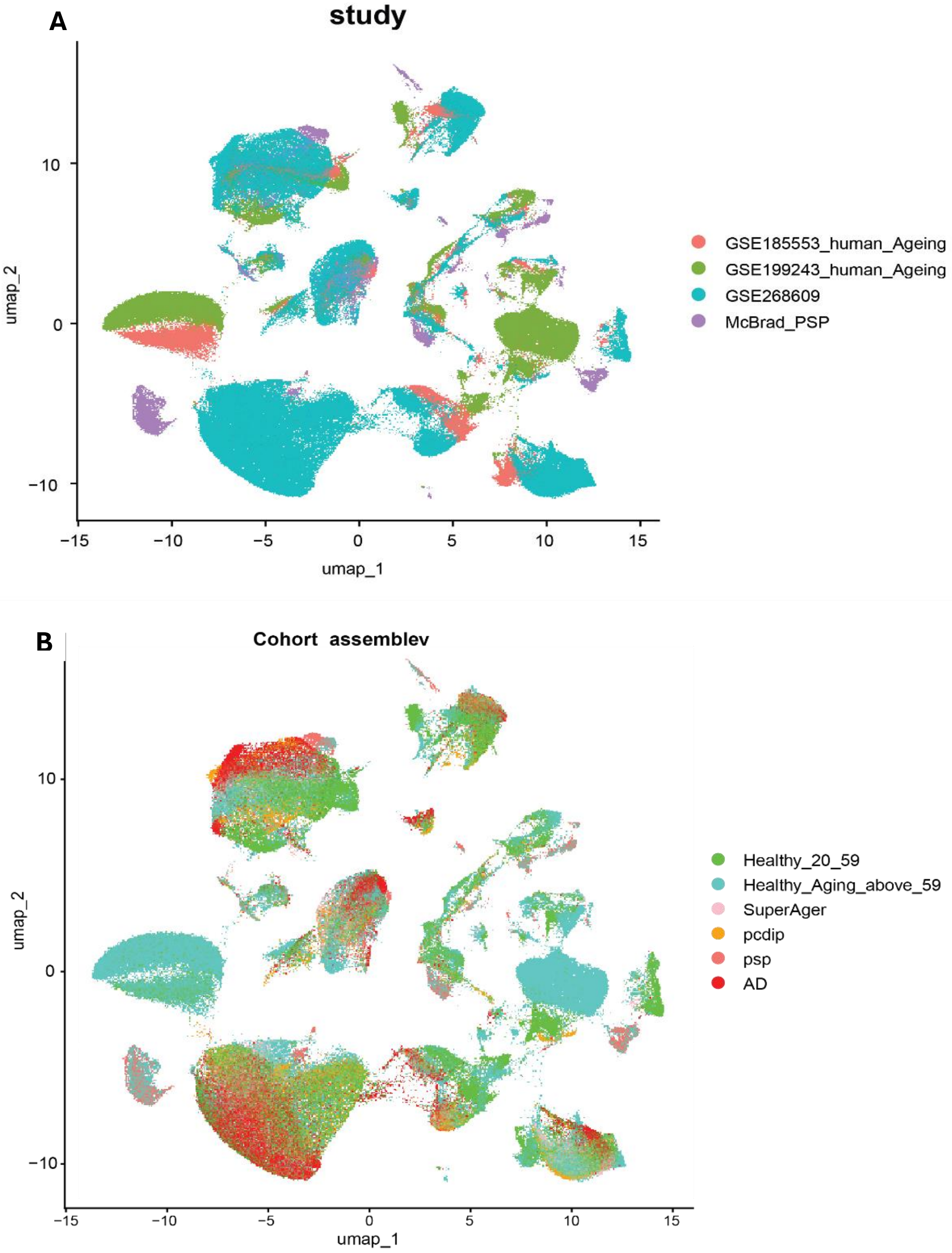


Supp. Fig. 7. UMAP plots illustrate the coordinates of cells integrated from different studies of Brain aging snRNAseq datasets. A. The UMAP plot illustrates cell distribution based on their study of origin. B. The UMAP plot illustrates cell clustering according to the brain diagnosis of the source samples.

Supp. Fig.8

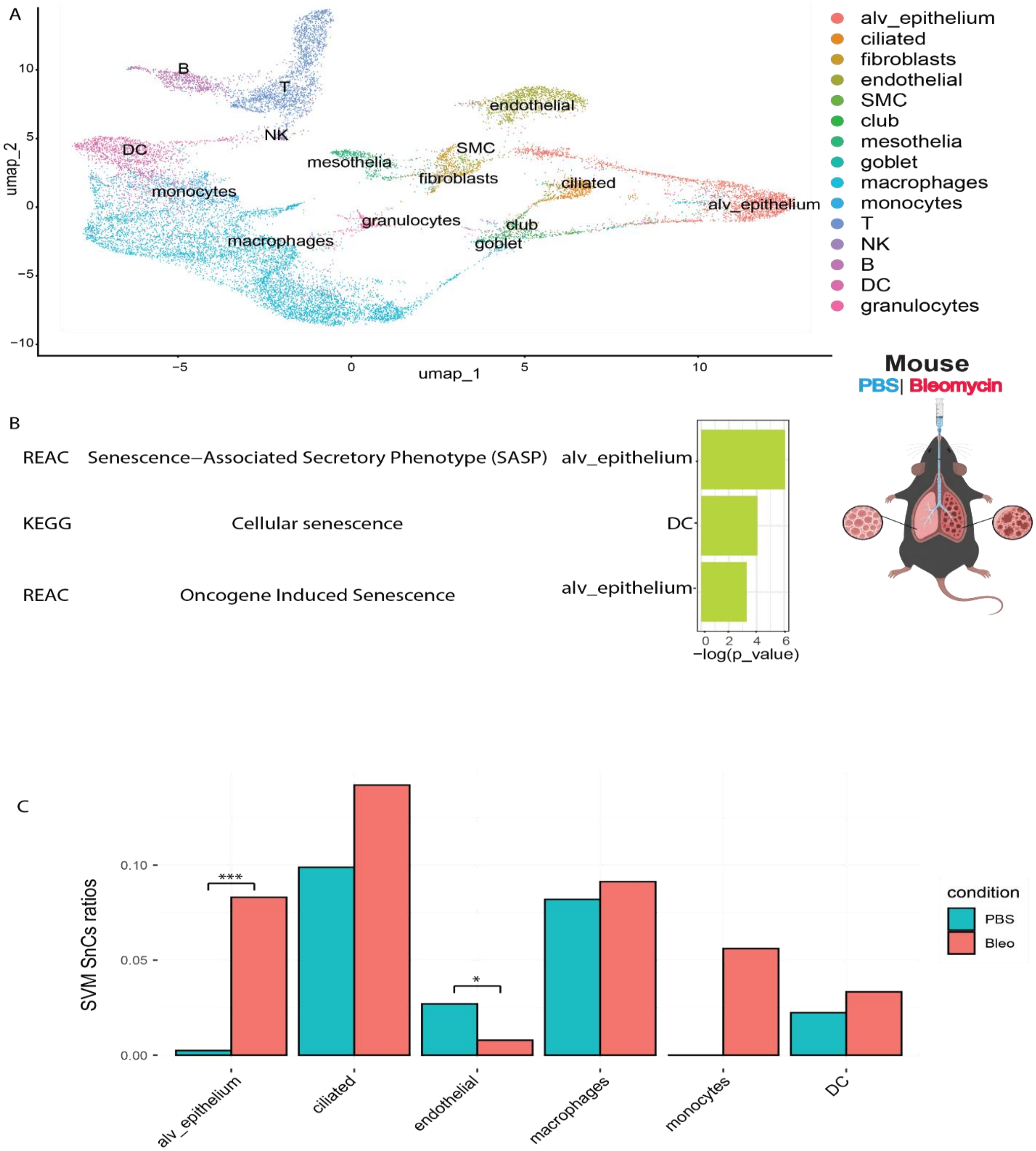



Supp. Fig. 8. Senescence detection in mouse lung fibrosis development model induced by Bleomycin lung infusion. Mice lungs were infused with PBS or Bleomycin and SnCs were detected using SenSeeQ A. UMAP plot illustrates the cellular coordinates of all cell types found in mouse lungs. B. Table of all detected cell type-specific SRPs. C. Comparisons of disease and normal senescent cell ratios across cell types. P values were computed using Chi-squared test for ratios comparisons.

Table 1. The distribution of cells across normal and pathological lung tissues in the studied datasets

| Study/dataset | Normal cells | Disease cells |
| --- | --- | --- |
| PF | 52,001 (Kaminski_2020)<br>21,424 (Sheppard_2020) | 13,113 (Sheppard_2020)<br>10,826 (Misharin_Budinger_2018)<br>82,742 (Kaminski_2020)<br>3,899 (Banovich_Kropski_2020) |
| ILD | 52,001 (Kaminski_2020)<br>21,424 (Sheppard_2020) | 7,391 (Sheppard_2020)<br>12,610 (Misharin_Budinger_2018)<br>17,019 (Lafyatis_2019)<br>2,338 (Banovich_Kropski_2020) |
| Pneumonia | 27,426 (Meyer_2021)<br>13,930 (Schiller_2020) | 15,921 (Lambrechts_2021) |
| Adenocarcinoma | 27,426 (Meyer_2021)<br>13,930 (Schiller_2020)<br>27,687 (Schiller_2021)<br>7,046 (Peer_Massague_2020) | 16,006 (Peer_Massague_2020)<br>24,898 (Thienpont_2018) |
| Brain aging | 31,287 GSE185553<br>68,540 GSE199243<br>88,082 GSE268609 | AD 40,503 (GSE268609)<br>PCDIP 21,579 (GSE268609)<br>PSP 18,370 (McBrad) |

Table 2. Cell type and study specific Senescence Predicting Coefficients (SPCs).
